# Water and Nutrient Inputs Shape Arctic Biocrust Bacterial Communities in Svalbard

**DOI:** 10.64898/2026.12.12.773316

**Authors:** Anastasiia Kolomiiets, Eva Hejduková, Ekaterina Pushkareva, Josef Elster, Burkhard Becker

**Affiliations:** Department of Experimental Plant Biology, Faculty of Science, University of South Bohemia, České Budějovice, Czech Republic; Centre for Polar Ecology, Faculty of Science, University of South Bohemia, České Budějovice, Czech Republic; Department of Phycology, Institute of Botany, Czech Academy of Sciences, Třeboň, Czech Republic; Institute for Plant Sciences, University of Cologne, Cologne, Germany; Department of Ecology, Faculty of Science, Charles University, Prague, Czech Republic

**Author notes:** Corresponding Authors: Anastasiia Kolomiiets, Institute of Botany of the CAS, v. v. i., Research Division Třeboň, Dukelská 135, 379 82 Třeboň, Czech Republic.

**Keywords:** biocrusts, High Arctic, nitrogen deficiency, nitrogen cycle, enzyme expression

## Abstract

Biological soil crusts are among the most important communities in recently deglaciated polar ecosystems, however, their taxonomic and functional responses to changing resource availability remain poorly understood. We combined metagenomic and metatranscriptomic analyses with *in situ* water and nutrient treatments across three sites along the elevation gradient in Svalbard, High Arctic. Communities were characterized before treatment in August 2022, shortly after summer experimental treatments in October 2022, and following overwintering in March 2023. Metagenomic and metatranscriptomic profiles differed in community composition, with heterotrophic bacterial groups dominating across sites and a greater relative representation of Cyanobacteriota, particularly Nostocales, at higher elevations. Functional profiles also varied spatially, with greater representation of transcripts associated with oxidative stress protection at the lowest elevation, potentially reflecting desiccation-related stress. In contrast, higher-elevation communities showed enrichment of functions associated with primary production and nutrient acquisition. Experimental water and nutrient additions caused limited changes in overall community composition among phyla but significant changes at the species-level OTUs as a short-term response. Treatment-associated differences detected possible legacy effects, although seasonal influences cannot be excluded. Differences between the genomic potential and transcriptional activity, together with site-dependent responses and experimental treatments, highlighted the complexity of microbial nitrogen metabolism in polar biocrusts. This study demonstrated that taxonomic stability relates to functional variability, emphasizing the importance of integrating metagenomic and metatranscriptomic approaches to understand microbial responses to environmental changes.

## Introduction

Svalbard is a unique region in the High Arctic, with approximately 40% ice-free land. The vegetation on Svalbard is dominated by biological soil crusts (biocrusts), with the latter making up to 80% of the vegetation in some localities [1]. Arctic biocrusts play a significant role as primary producers, diazotrophs, and generally in the nitrogen cycle and soil stabilisation in arid ecosystems [2, 3]. They are complex communities of prokaryotes and eukaryotes — consisting often of several hundred different species [4–6], including bacteria, algae, mosses, lichens, and fungi — living on or just below the soil surface [2, 4]. The composition of biocrusts may vary, ranging from cyanobacteria- or microalgae-dominated communities to those dominated by lichens or bryophytes [7]. Metagenome analysis reveals the total community structure (passive microbiome), whereas metatranscriptome analysis provides an overview of the processes and microorganisms with active gene expression (active microbiome) [8].

Biocrusts are the most important players in terrestrial atmospheric nitrogen fixation in the Arctic, a process carried out predominantly by cyanobacteria (e.g., *Nostoc*) within the crust community [3, 9]. These organisms convert inert atmospheric N₂ gas into bioavailable forms, for instance, ammonium (NH₄⁺), which can then be used by plants and other microorganisms [3, 10]. This input is crucial in polar ecosystems, which are typically nitrogen-limited [11–12], as nitrogen deposition from the atmosphere is low (74 mg/m²yr in Ny-Alesund [13]) compared to 500 – 1000 mg/m²yr in continental Europe [14].

The nitrogen cycle in Arctic soils is primarily driven by organic matter decomposition, which is slow because of cold temperatures [15]. The limited nutrient availability in Arctic soils is commonly attributed to the harsh climate, which suppresses microbial activity and slows nutrient turnover [16]. Consistent with this understanding, rising temperatures [11] and, indirectly, permafrost thaw [17] have been shown to enhance nitrogen availability and cycling in Arctic ecosystems. The nitrogen cycle is also influenced by the abundance and diversity of microorganisms, such as bacteria and fungi, which play a key role in the decomposition of organic matter, diazotrophic activity, and the conversion of nitrogen compounds [18].

Microenvironmental data (soil chemistry, temperature, humidity, snow accumulation) are important for biocrust bacterial communities in polar regions [19], especially along the elevation gradient, and may affect taxonomic composition.

Previous studies from our collaborative project characterised environmental parameters, seasonal variation of microalgal (including Cyanobacteria) and fungal diversity and abundance, and photosynthetic activity of Svalbard biocrust communities [20–21]. In this study, we hypothesized that passive and active bacterial communities differed in polar biocrusts. Moreover, additional water and nutrient treatments could potentially alter taxonomic composition, nitrogen cycle enzyme expression, and metabolic activity in the active bacterial microbiome in desiccated and nitrogen-deficient biocrusts. Building on the previous findings, we describe an *in situ* water- and nutrient-addition experiment across an elevation gradient, using metagenomic and metatranscriptomic approaches to assess bacterial community composition and active metabolic processes. Given widespread nitrogen limitation in Arctic terrestrial ecosystems, we focused particularly on nitrogen cycling.

## Materials and Methods

### Study sites

In August 2022, three study sites with ≥80% biocrust cover and sparse vegetation were established near Longyearbyen, Svalbard (Fig. 1; [20–21]). Site 1 (Bjørndalen valley, 47 m a.s.l.) was surrounded by tundra and featured bryophyte-rich crusts, where wind removed snow cover and restricted vascular plant growth [21]. Sites 2 and 3 (Breinosa mountain slopes, 409 m and 519 m a.s.l., respectively) were situated in poor tundra. While site 2 comprised a dark, compact, and homogeneous biocrust, site 3 was distinguished by a higher abundance of lichens.

**Figure 1.**
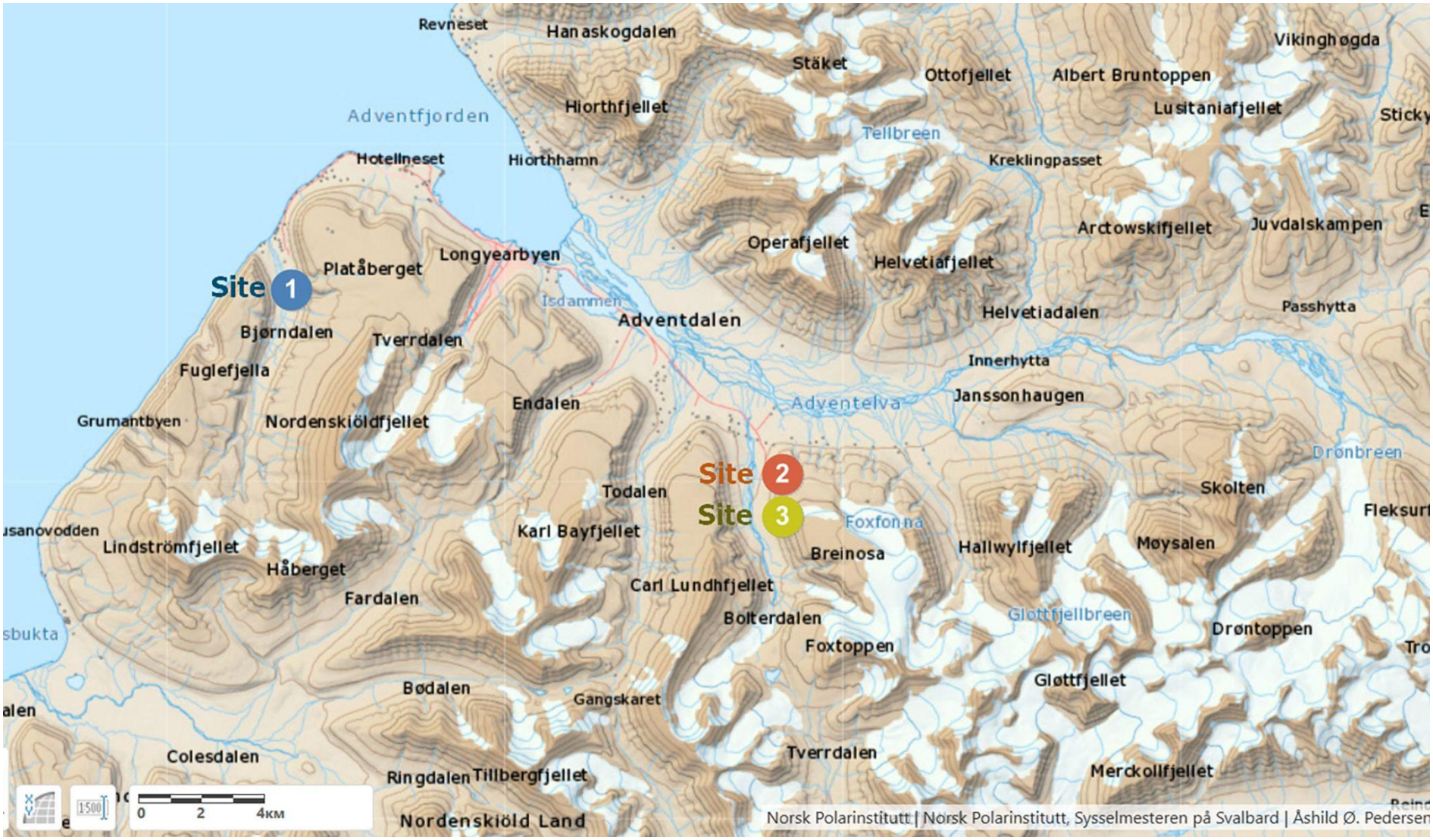
Map of sampling sites in the vicinity of Longyearbyen (Svalbard, High Arctic; Norwegian Polar Institute). Alt text: Location of the sampling site in Bjørndalen valley and two sampling sites on Breinosa mountain slopes in the vicinity of Longyearbyen in Svalbard.

### Experimental field set-up and sampling — overview

For the field experiment, the upper 2 cm of biocrusts were transferred into perforated 15-cm Petri dishes (and plastic bowls at site 1) and returned to their original locations (Fig. 2A). At each site, 3–4 replicate dishes were randomly assigned to one of three treatments (Fig. 2B): (I) non-manipulated controls, (II) distilled water addition, and (III) nutrient and water addition. Prior to manipulation in August 2022, baseline chemical samples were collected (Fig. 2C). Site 1 exhibited the highest pH, total carbon (TC), nitrogen (TN), and phosphorus (TP), but the lowest water content (WC). Conductivity remained consistent across all sites [20].

**Figure 2.**
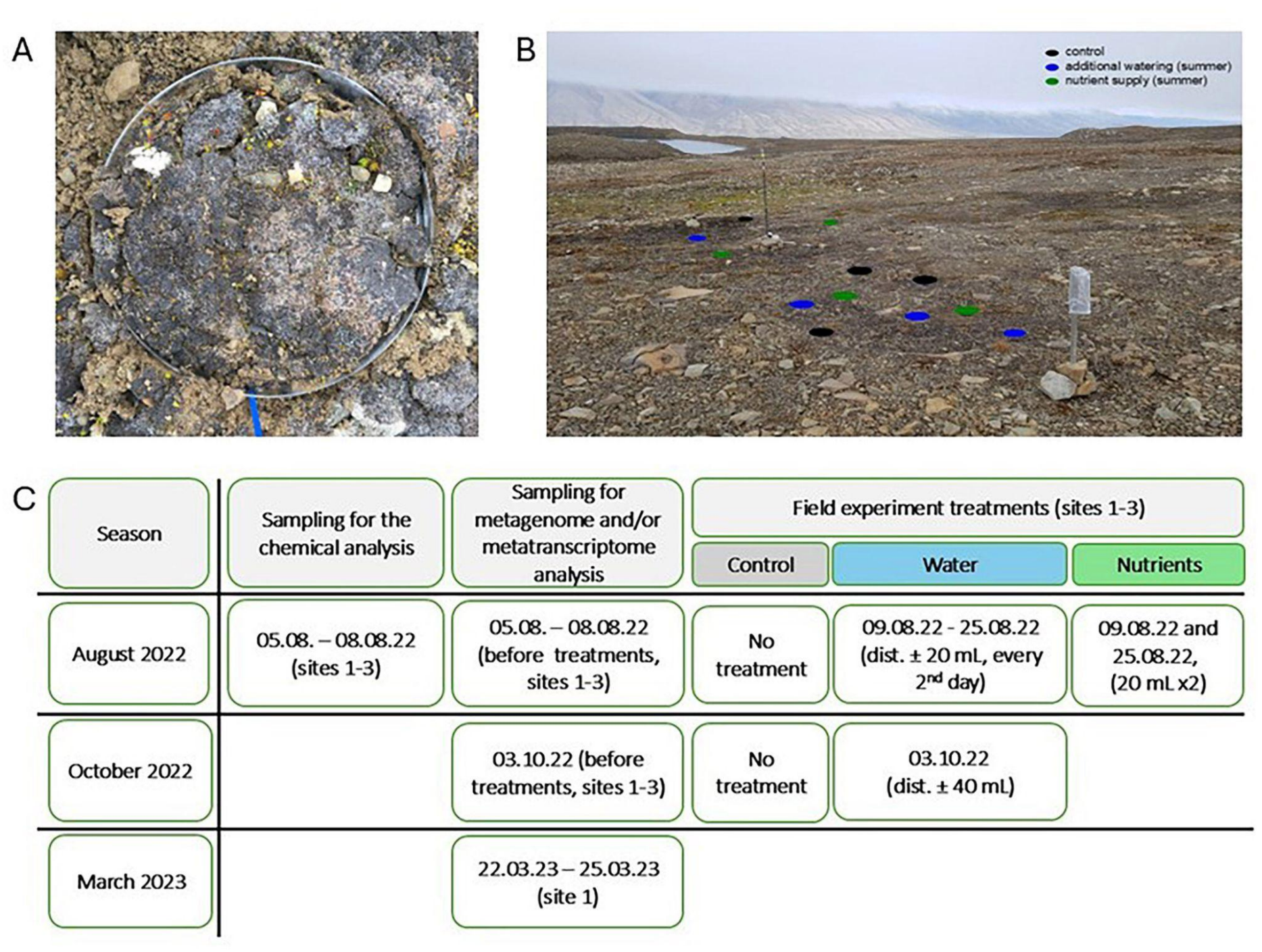
(A) Biocrust in a 15-cm-diameter Petri dish. (B) Field experiment at sampling site 3. (C) Schematic overview of the field experiment workflow. Alt text: Photos and scheme labelled A–C. A shows the biocrust in a Petri dish. B shows placement of Petri dishes with biocrusts intended for different experimental treatments. C shows the field experiment workflow in different seasons.

The water treatment (blue dishes) received ∼20 mL of distilled water every second day in August 2022 and a 40 mL application in October 2022, totalling 180–220 mL per vegetative season (Fig. 2C). The nutrient treatment (green dishes) involved two 20 mL applications (40 mL total) in August 2022 of diluted, modified Bold’s Basal Medium (BBM; Bold, 1949) enriched with glucose, beef, and yeast extracts. This supplied excess nutrients, including 0.082 g NO_3_^-^, 0.106 g PO_4_^3-^, and 0.6 g K^+^ (Table S1). For metagenome and metatranscriptome analyses, five baseline samples per site were collected pre-experiment. Following treatments, 6–8 samples were collected in October 2022 and March 2023 (Site 1 only; Fig. 2C), with sequencing protocols detailed in [20].

### Isolation of DNA and RNA

For metagenomic analysis, 5 replicates were collected per site; for metatranscriptomic analysis, 4 replicates were collected per treatment. The DNA and RNA isolation and sequencing are described in detail in [20]. In brief, DNA and RNA were extracted using the DNeasy PowerSoil Pro Kit (QIAGEN, USA) and NucleoBond RNA Soil Mini Kit (Macherey-Nagel, Germany), respectively, following the manufacturers’ protocols. Metagenomic and metatranscriptomic sequencing (including rRNA depletion) were performed at the Cologne Centre for Genomics (Germany) using the Illumina NovaSeq 6000 platform.

### Metagenome and metatranscriptome analysis

Metagenomic and metatranscriptomic analyses followed [20], with modifications. Analyses were primarily performed in Omicsbox (v. 3.5.3; [22]) using default settings unless otherwise specified. Reads were trimmed with Trimmomatic (v. 0.39; [23]) and rRNA was removed using SortMeRNA with all available target databases [24]. Bacterial reads were identified using Kraken 2 (v. 2.1.3; [25–26]) against the RefSeq 2024-11 WGS database. For the metagenomes, contigs were assembled with MEGAHIT [27], and genes were predicted using Prodigal [28–29].

For metatranscriptomes, mRNA transcripts were assembled with Trinity [30–31] using Galaxy Australia [32]. Samples were assembled individually for differential abundance analysis and by season for nitrogen cycle analysis. Assembled transcripts were clustered with CD-HIT (95 % similarity threshold; v. 4.8.1; [33–34]).

Differential abundance analysis of taxa (DAAT) compared reference (R) and contrast (C) samples at the species level. Pairwise comparisons were made among the three sites along the elevation gradient for samples collected before experimental treatments in August 2022: site 1/R vs site 2/C, site 1/R vs site 3/C, and site 2/R vs site 3/C. Samples in October 2022 and March 2023 were compared as: control/R vs water/C, control/R vs nutrients/C, and water/R vs nutrients/C for each site. TMMwsp was used as a normalization method, followed by a GLM Likelihood ratio test. Differential Abundance Analysis of Functions followed the DAAT experimental design and assessed differentially abundant functional features.

For both datasets, functional annotation was performed using EggNOG Mapper (v. 2.1.13; taxonomic scope – Bacteria, target orthologs - all; [35]). Annotation results were merged with the Prodigal and CD-HIT outputs. Transcript-level count tables were generated by the RNA-Seq Read Quantification tool (RSEM v.1.3.3; Bowtie2 v. 2.5.3; [36–37]). KEGG Pathway Analysis was performed by integrating EggNOG annotations and bacterial enzyme codes [38]. The nitrogen metabolism enzyme sequences were grouped by reactions in the OmicsBox Pathway Result Viewer. Counts for selected enzyme sequences were extracted from count tables using MS Access. CPM values (counts per million) for each nitrogen cycle enzyme were scaled to the total counts for all nitrogen cycle enzymes in the sample and multiplied by 10^4^. Mean values were log10-transformed for nitrogen-cycle modelling.

### Statistical analysis

Statistical analyses were performed in R (v. 4.5.3). Raw reads were normalised to relative abundances to assess the taxonomic composition of active and passive microbial communities. To evaluate significant differences in both taxonomic relative abundances and nitrogen cycle gene expression (scaled CPM10K values) across sites or treatments, we applied the Kruskal-Wallis test followed by Dunn’s post hoc test, as the data did not pass a normality test (Shapiro–Wilk). For two-group comparisons (between specific treatments at one site), the Wilcoxon rank-sum test was used. All statistical tests were adjusted for multiple comparisons using the Benjamini-Hochberg false discovery rate (FDR) correction (P*_adj_* ≤ .05).

## Results

### Overview of the metagenomic and metatranscriptomic datasets

Metagenomic sequencing yielded 18.5–51.6 million raw reads per sample. After quality filtering (retaining up to 96.3%) and rRNA removal (0.26%), assembly across all sites produced 2.95 million sequences. From these, 3.8 million genes were predicted, with 34.2% successfully assigned EggNOG GO annotations.

Metatranscriptomic samples generated 16.2–62.4 million reads per sample, except for three March 2023 samples (two controls, one water-treated sample) that yielded only 2.5–4.4 million reads. Following quality filtering (up to 99.5% survival), putative mRNA comprised 9.4–38.4% of total RNA. Bacteria accounted for up to 97.8% of all classified reads (including 42.6% Cyanobacteria). After assembly and clustering to reduce redundancy, the final datasets contained up to 306,600 non-redundant bacterial transcripts.

### Bacterial community composition in active and passive microbiome

In August 2022, bacterial active (metatranscriptome) and passive (metagenome) microbiomes were similar to each other in sites 2 and 3, whereas site 1 had a different bacterial composition (Fig. S1A/B). Pseudomonadota, Actinomycetota, and Cyanobacteriota dominated across sites, with more than 70% of the reads in active and passive bacterial microbiomes (Fig. 3A). In the passive microbiome, Actinomycetota, Acidobacteriota, and Cyanobacteriota differed significantly between sites 1 and 2, Planctomycetota between sites 1 and 3, and Bacillota between site 1 and both sites 2 and 3 (Fig. 3A; Table S2).

**Figure 3.**
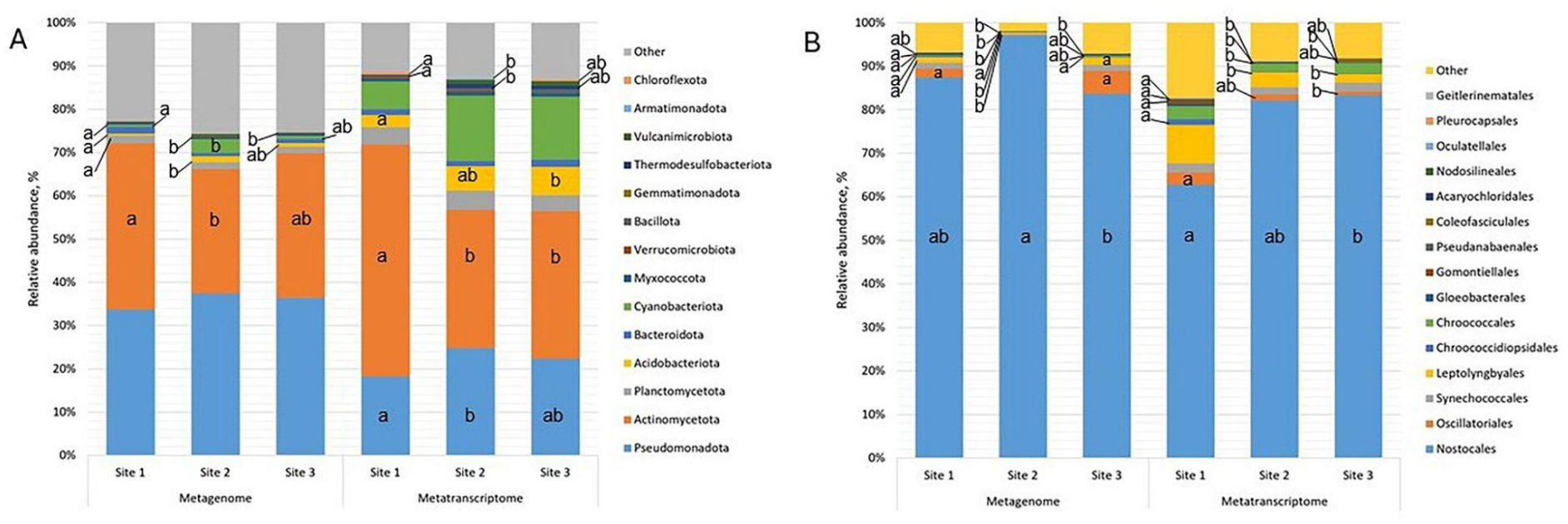
Relative biocrust taxonomic composition at the experimental sites in August 2022 in metagenomes (passive microbiome) and metatranscriptomes (active microbiome): A) bacterial and (B) cyanobacterial community. Taxa that are not in the top 10 are grouped as Other. Bars indicate the average percentage of 5 replicates. Same letters indicate no statistical differences between the samples according to Dunn’s post hoc test (p*_adj_* < .05). Alt text: Graphs labelled A and B. A shows the relative taxonomic composition in bacterial and B in cyanobacterial active and passive microbiomes along the elevation gradient.

The share of sequence reads assigned to Pseudomonadota decreased in the active microbiome, while Actinomycetota increased at all three sites and constituted about 50% of the reads in site 1 (Fig. 3A). Planctomycetota, Acidobacteriota, and Cyanobacteriota had higher relative abundance across the sites in comparison to the passive microbiome, particularly at sites 2 and 3. Moreover, Pseudomonadota, Thermodesulfobacteriota, and Chloroflexota were significantly different between sites 1 and 2 (Table S3). Actinomycetota significantly differed at site 1 from both sites 2 and 3, whereas Acidobacteriota was significantly different only at sites 1 and 3.

Cyanobacterial community composition was examined given the prominence of Cyanobacteriota for nitrogen cycle research. There was greater similarity between sites 2 and 3 in the metatranscriptome than in the metagenome (Fig. S1C/D). Nostocales dominated across sites, however, its percentage of reads decreased in the active microbiome, whereas Leptolyngbyales and Chroococcales were more prominent, particularly at site 1 (Fig. 3B). In metagenomes, Chroococcidiopsidales and Gloeobacterales differed significantly between sites 1 and 2, and Nostocales and Gomontiellales between sites 2 and 3 (Table S4). Moreover, Chroococcales, Leptolyngbyales, and Oscillatoriales differed significantly between sites 1 and 2, and between sites 2 and 3. In the active microbiome, Oscillatoriales and Nostocales differed significantly in sites 1 and 3; Acaryochloridales and Geitlerinematales – in sites 1 and 2; but Gomontiellales and Chroococcidiopsidales in site 1 in comparison to sites 2 and 3 (Table S5).

### Bacterial community composition changes upon experimental treatments

The active bacterial microbiome (Fig. 4A) was not significantly different among the experimental treatments at all three sites for bacteria in October 2022 (Fig. S2A–C). At site 1, treatments caused only minor fluctuations, maintaining stable heterotrophic dominance of Actinomycetota and Pseudomonadota in the active bacterial community. At sites 2 and 3, their relative abundance decreased, meanwhile, the proportion of Cyanobacteria increased to 19% of total abundance.

**Figure 4.**
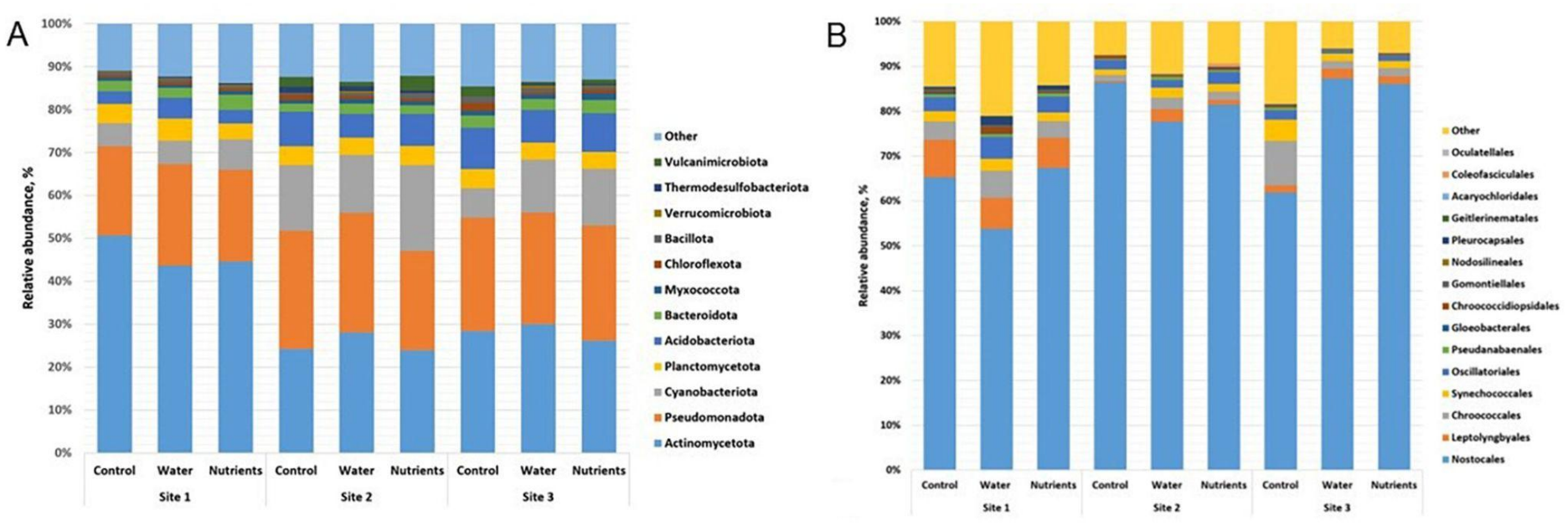
Relative taxonomic composition (percentage of assigned reads) of the experimental sites after the experimental treatments in October 2022 of the active microbiome: A) bacterial and (B) cyanobacterial community. Taxa that are not in the top 10 in the samples are grouped as Other. Bars indicate the average percentage of replicates in sites 1, 2, and 3 (control: n = 2; 3; 1; water: n = 3; 3; 4; nutrients: n = 4; 2; 3), respectively. Alt text: Graphs labelled A and B. A shows the relative taxonomic composition in bacterial and B in cyanobacterial active microbiomes upon the experimental treatments along the elevation gradient.

In October 2022, the active cyanobacterial community composition was also dominated by the order Nostocales (Fig. 4B), similarly to the active cyanobacterial microbiome in August 2022 (Fig. 3B). The relative abundance of Nostocales was considerably lower at site 1, with a higher proportion of Leptolyngbyales. Low-abundant taxa were more abundant at site 1 in all treatments. Sites 2 and 3 showed a higher proportion of Nostocales, except for the control in site 3, where a higher presence of Chroococcales, Synechococcales, and low-abundance taxa was detected. The cyanobacterial composition was also not significantly different among the experimental treatments across all three sites (Fig. S2D–F).

Following the overwintering, metatranscriptomic analysis was restricted to site 1 in March 2023 because snow and ice prevented sampling at higher elevations. Bacteroidota, Acidobacteriota, Verrucomicrobiota, and Myxococcota differed significantly between water and nutrient treatments, whereas Thermodesulfobacteriota and Chloroflexota differed between control and nutrient treatments (Fig. 5A; Fig. S3A; Table S6). Nostocales showed lower relative abundance following water treatment, although overall cyanobacterial community composition remained similar across treatments (Fig. 5B; Fig. S3B).

**Figure 5.**
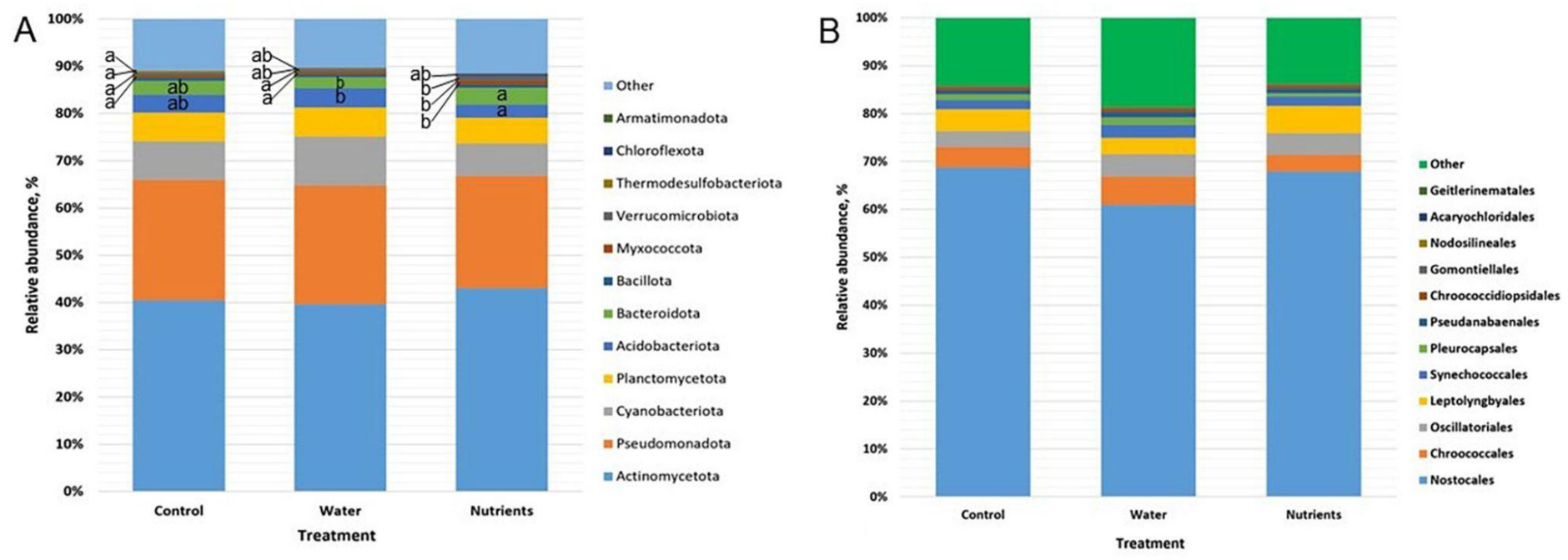
Relative taxonomic composition (percentage of assigned reads) of experimental site 1 after the experimental treatments in March 2023 of the active microbiome: A) bacterial and (B) cyanobacterial community. Taxa that are not in the top 10 in the samples are grouped as Other. Bars indicate the average percentage across replicates (control: n = 5; water treatment: n = 5; nutrient treatment: n = 4). Same letters indicate no statistical differences between the samples according to Dunn’s post hoc test (p*_adj_*≤ .05). Alt text: Graphs labelled A and B. A shows the relative taxonomic composition in bacterial and B in cyanobacterial active microbiomes upon the experimental treatments at site 1 in March 2023.

### Differentially abundant OTUs in active microbiome

The biggest differences in OTUs composition were observed between site 1 and site 2/site 3, whereas site 2 and site 3 differed less (Fig. 6A; Table S7–9). Bacterial differentially abundant OTUs belonged mainly to Actinomycetota, Bacillota, Bacteroidota, Cyanobacteriota, Acidobacteriota, and Pseudomonadota in comparisons between site 1 and site 2/site 3.

**Figure 6.**
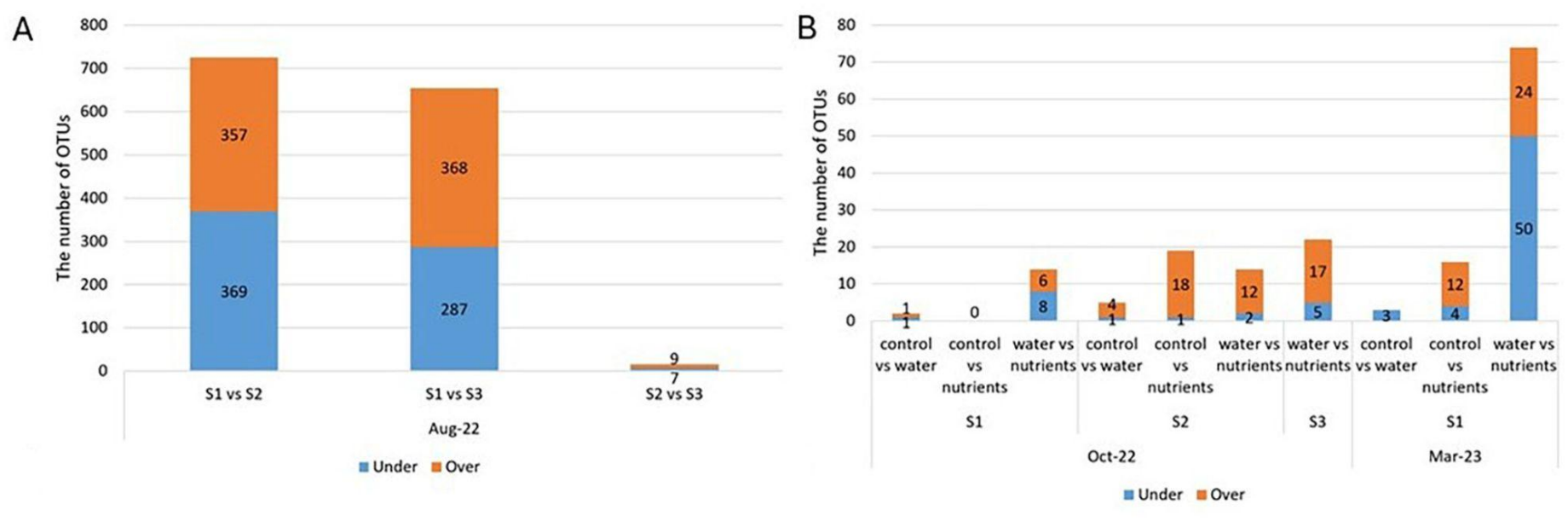
(A) The differentially abundant OTUs in pairwise comparisons of experimental sites 1–3 and (B) treatments in different seasons (reference (R) and contrast (C) conditions; OVER-tag –enriched contrast; UNDER-tag – enriched reference). Alt text: Graphs labelled A and B. A shows the differentially abundant bacterial OTUs in pairwise comparisons of sites, and B shows experimental treatments in the active bacterial microbiome.

Compared with the pronounced differences between site 1 and sites 2/3, experimental treatments caused substantially smaller shifts overall, with nutrient addition generally producing the strongest response (Fig. 6B). At site 1, the *water (R) vs nutrient (C)* comparison had a stronger response, than *control (R) vs water (C)*, while *control (R) vs nutrient (C)* treatment yielded no significant differences (Fig. 6B; Table S10–11). All significant OTUs were mainly from Bacillota, Pseudomonadota, Bacteroidota, and Cyanobacteriota.

At site 2, nutrient addition induced the strongest response, with most differentially abundant OTUs enriched under nutrient treatment in both *control (R) vs nutrient (C)* and *water (R) vs nutrient (C)* comparisons (Fig. 6B; Table S12–14). These OTUs belonged predominantly to Actinomycetota, Cyanobacteriota, Pseudomonadota, and Bacteroidota. The *control (R) vs water (C)* comparison revealed fewer changes.

At site 3, comparisons with control samples were excluded because the control was represented by a single replicate. Nutrient treatment resulted in more differentially abundant OTUs than water treatment, predominantly from Pseudomonadota, Bacteroidota, Bacillota, and Actinomycetota (Fig. 6B; Table S15).

For the March 2023 samples (site 1 only), the *control* (R) *vs water (C)* comparison revealed few differentially abundant OTUs enriched in control samples only (Fig. 6B; Table S16–18). In contrast, the *control* (R) *vs nutrients (C)* comparison showed a stronger response under nutrient treatment. The *water (R) vs nutrients (C)* comparison yielded the largest number of differentially abundant OTUs, predominantly enriched upon water treatment. Nutrient-enriched OTUs belonged to several major bacterial lineages, including Pseudomonadota, Bacteroidota, Actinomycetota, Verrucomicrobiota, Bacillota, and Cyanobacteriota.

### The nitrogen cycle driven by active and passive microbiomes in biocrusts

Differences in cyanobacterial communities, particularly order Nostocales, prompted the assessment of the bacterial nitrogen cycling potential (metagenome) and activity (metatranscriptome) across sites and treatments (Fig. S4). Discrepancies between the abundance and expression of nitrogen metabolism genes (Fig. S5AB) were observed and summarised in Fig. 7A/B. Significantly different expression values for each enzyme are shown in Fig. S8.

**Figure 7.**
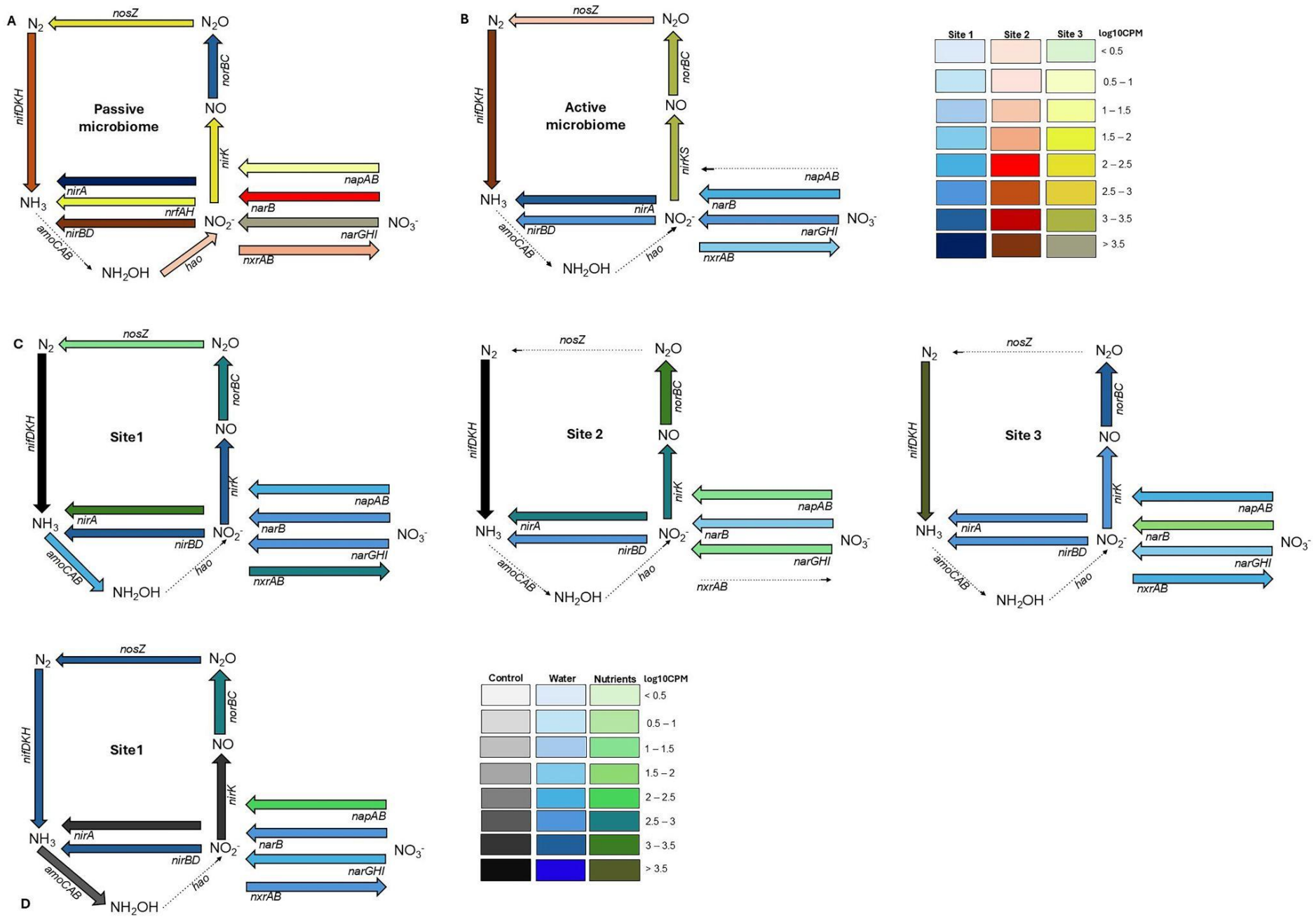
The comparison of the nitrogen cycle in (A) passive and (B) active microbiome in August 2022 and the effect of additional water and nutrients across sites in (C) October 2022 and (D) March 2023. To highlight the differences, the site with the most abundant (metagenome) or most expressed (metatranscriptome) gene is indicated using different colours. The values are coded by colour intensity. The individual nitrogen cycles for each site and treatment are found in the supplement (Fig. S5–7). Dashed lines indicate that the enzyme expression was low or not detected. Dinitrogen fixation (*nifDKH* – nitrogenase), nitrification (*amoCAB* – ammonia monooxygenase; *hao* – hydroxylamine oxidoreductase; *nxrAB* – nitrite oxidoreductase), denitrification (*napAB* – periplasmic nitrate reductase; *nirKS* – nitrite reductase; *norBC* – nitric oxide reductase; *nosZ* – nitrous oxide reductase), assimilatory nitrate reduction (ANR; *narB* – nitrate reductase; *nirA* – nitrite reductase), and dissimilatory nitrate reduction (disNR; *narGHI* – nitrate reductase; *nirBD* – dissimilatory nitrite reductase). Alt text: Graphs labelled A to D. A and B summarize the highest expression values for each enzyme in the nitrogen cycle driven by passive and active microbiomes in biocrusts. C and D show the expression values for each enzyme in the nitrogen cycle driven by the active microbiome upon experimental treatments.

In August 2022, metagenomes from sites 2 and 3 showed the highest abundance of genes involved in inorganic nitrogen transformations (Fig. 7A; Fig. S5A). Nitrogen fixation potential and activity were particularly prominent at site 2, consistent with the dominance of diazotrophic Nostocales (Fig. 3B). Although potential nitrification activity (*hao* and *nxrAB*) was detected at site 2, ammonia oxidation was not detected. Moreover, hydroxylamine oxidation was not detected in metatranscriptomes (Fig. 5B).

In contrast, metatranscriptomes showed higher expression of genes involved in assimilatory (*narB; nirA*) and dissimilatory (*narGHI; nirBD*) nitrate/nitrite reduction and nitrification (*nxrAB*) at site 1 (Fig. 7B; Fig. S5B). The denitrification process was indicated by *nirKS* and *norBC* activity at site 3, whereas the *napAB* enzyme expression was not detected.

In October 2022, water and nutrient treatments altered the expression of nitrogen cycling genes across the elevation gradient (Fig. 7C; Figs. S6, S9). At site 1, water addition generally enhanced dissimilatory nitrate reduction (DisNR; *narGHI, nirBD*), along with some genes involved in assimilatory nitrate reduction (ANR; *narB*) and denitrification (*napAB*, *nirKS*). Notably, *napAB* expression was detected across all treatments only at site 1, whereas nitrogen fixation was highest in controls (Fig. S6A). Ammonia oxidation, undetected in August, was observed only at site 1 in October, with the highest expression following water addition (Fig. 7C). Hydroxylamine oxidation remained undetected across all sites and treatments. At sites 2 and 3, neither ammonia oxidation nor nitrous oxide reduction was detected (Fig. 7C), while nitrate reduction and nitrite oxidation were occasionally detected in controls (Fig. S6A). At site 2, *nifDKH* expression was highest in controls but remained strong following nutrient addition.

In March 2023, most nitrogen cycling processes at site 1 showed the highest expression upon water and nutrient treatments, consistent with the October pattern (Fig. 7D; Figs. S7, S10).

### Active metabolic processes in bacterial biocrust communities

#### Significant functional features between experimental sites

Significant functional features were identified and classified as UNDER or OVER according to their enrichment in the reference or contrast condition, respectively. Before experimental treatments (August 2022), functional profiles differed substantially among sites (Fig. 8).

**Figure 8.**
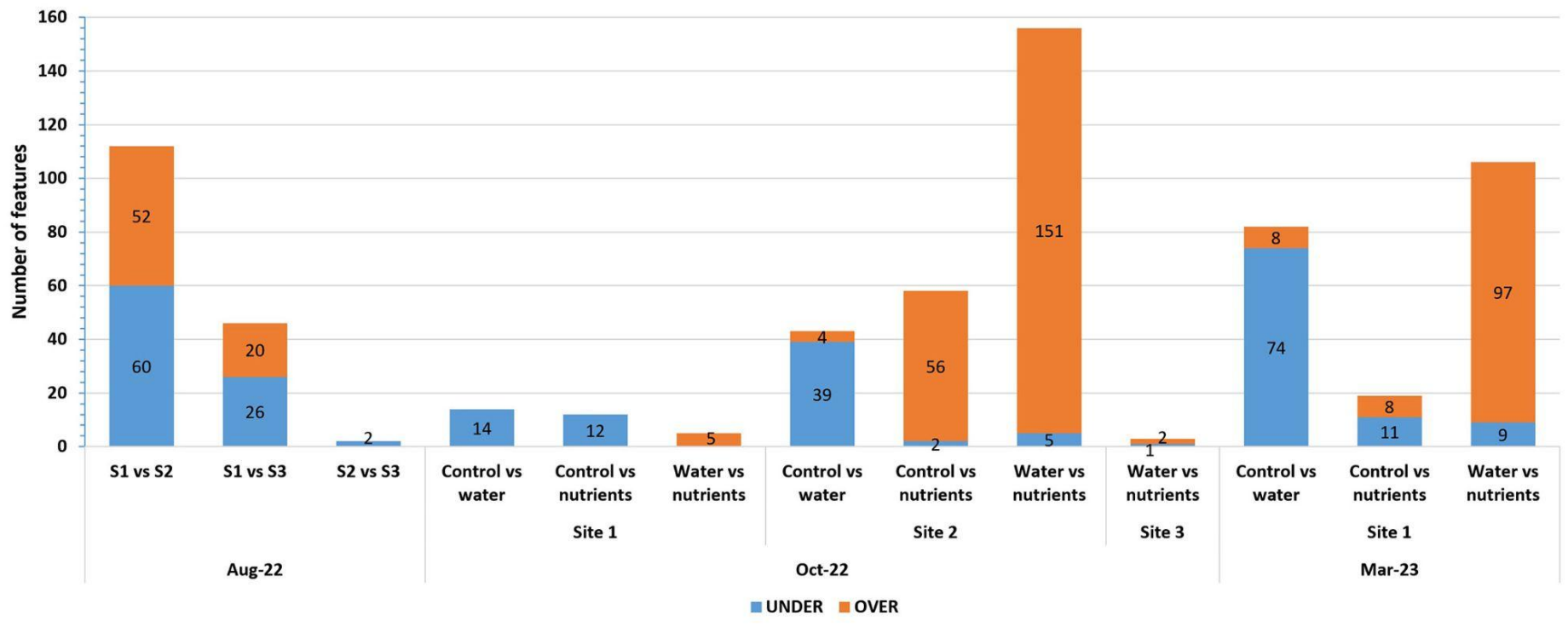
The differentially abundant features in pairwise comparisons of experimental sites 1–3 and treatments in different seasons (reference (R) and contrast (C) conditions; OVER-tag – enriched contrast; UNDER-tag – enriched reference in the pairwise comparisons). Alt text: The graph summarizes the pairwise comparisons of experimental sites in August 2022 and treatments in October 2022 and March 2023.

The *site 1* (R) *vs site 2* (C) comparison (Fig. 8; Table S19) revealed that features enriched in site 1 mainly involved catalase activity, glutathione-related detoxification, DNA repair, and many others involved in maintaining cellular homeostasis. Site 2 was characterised by nitrogen-related processes, ammonium transport, carbon fixation/photosynthesis-related annotation, phosphate transport, and carbohydrate metabolism.

The *site 1* (R) *vs site 3* (C) comparison (Fig. 8; Table S20) showed differences in functions related to nitrogen compound conversion and photosynthetic activity (nitroreductase, DSBA-like thioredoxin domain, and chlorophyll/tetrapyrrole-related metabolism) in site 3. Site 1 showed enrichment of redox-related functions, including glutathione S-transferase and thioredoxin-like domains, as well as features involved in cellular regulation, electron transport, and DNA maintenance.

The *site 2* (R) *vs site 3* (C) comparison showed the fewest differential features (Fig. 8; Table S21). Both were enriched at site 2 and included an anthranilate synthase-related feature involved in tryptophan biosynthesis and a cysteine-rich domain annotation.

#### Enriched features after experimental treatments in October 2022

At site 1, in the comparison of *control* (R) *vs water* (C), only control samples showed significant functions related to carbon metabolism, RNA/DNA maintenance, membrane lipid modification, and others (Fig. 8; Table S22). Similarly, the *control* (R) *vs nutrients* (C) comparison (Table S23) revealed functions related to DNA maintenance, thiamine biosynthesis, carbohydrate metabolism, and other cell-supporting features. The *water* (R) *vs nutrient* (C) comparison showed only a few differentially abundant features, primarily associated with cellular maintenance enriched under nutrient treatment (Table S24).

At site 2, the *control (R) vs water (C)* comparison showed predominantly control-enriched functions related to cobalamin and glutathione biosynthesis, sulphur and carbohydrate metabolism, DNA maintenance, electron transport, and photosystem II repair (Fig. 8; Table S25). Water-enriched features were fewer and mainly associated with cobalamin binding and cellular maintenance. In contrast, nutrient addition (*control (R) vs nutrient (C);* Table S26) resulted in enrichment of functions related to cell wall formation, biosynthesis (amino acid, heme and chlorophyll, lipopolysaccharide), RNA maintenance, and electron transport. Only two features, both associated with oxidative stress protection (glutathione peroxidase activity), were enriched in controls. The *water (R) vs nutrient (C)* comparison likewise showed a strong nutrient-associated response (Table S27), involving cobalamin metabolism, biosynthetic (cell envelope, lipids, heme and chlorophyll, amino acid) processes, nucleic acid regulation, osmoprotection (glycine betaine), and photosystem II maintenance. Under the water treatment, most of the functions were related to oxidative stress protection.

At site 3, only 3 features differed significantly in the *water (R) vs nutrients (C)* comparison (Table S28). Pore formation associated with passive diffusion of low-molecular weight compounds was enriched upon water treatment, whereas histidine biosynthesis was enriched under nutrient treatment.

#### Enriched features after experimental treatments and overwintering in March 2023

In the *control (R) vs water (C)* comparison (Fig. 8; Table S29), control samples were enriched in features related to oxidative stress protection (thioredoxin and iron-sulphur protein subunits), light harvesting-related proteins, metabolism of various compounds (amino acids, riboflavin, and sulphate), whereas water-treated samples showed enrichment of features related to basic cellular functions. In *the control (R) vs nutrients (C)* comparison (Fig. 8; Table S30), control samples were more enriched in glutamine and histidine metabolic activity, while nutrient-treated samples showed enrichment of fatty acid biosynthesis-related features. The *Water (R) vs nutrient (C)* comparison revealed a broader set of nutrient-associated features (Fig. 8; Table S31), mainly related to thioester, thiosulfate, lipid, and amino acid metabolism. Annotations associated with oxidative stress protection (catalase subunits) and nitrogen assimilation (glutamine synthetase) were annotated in water-affected samples.

## Discussion

### Response of biocrust microbiota to field manipulation

Field manipulation experiments in Svalbard have addressed various climate-related variables, including temperature, precipitation, snow and ice cover, light, grazing, nutrient availability, and vegetation changes [39]. These parameters are expected to be heavily impacted by climate change and capable of further inducing complex biological and climate interactions. Particularly, nitrogen and phosphorus availability regulate Arctic plant productivity, microbial activity, decomposition, and carbon storage [40].

### Taxonomic variation of active and passive microbiome in biocrusts

The dominance of heterotrophic microorganisms Pseudomonadota and Actinomycetota was observed in both active and passive biocrust microbiomes regardless of the site before the experimental treatments in August 2022. This aligns with the known core microbiomes of high-latitude Arctic biocrusts [5–6]. Low-elevation site 1 was rich in organic compounds [20], which might contribute to a higher abundance of heterotrophic microbiota in comparison to photoautotrophic microorganisms [21]. As the elevation gradient increased to Sites 2 and 3, Cyanobacteriota transcription increased, accompanied by a corresponding reduction in Actinomycetota dominance. This might indicate a distinct shift in metabolic priorities at higher altitudes to photoautotrophic and nitrogen-fixing microorganisms [41], which is related to a lower amount of organic compounds in sites 2 and 3 [20] and a milder effect of desiccation due to snow glacier meltwater supply, clouds, and dense fogs in summer period [21] which may bring additional (NO_3_^-^) nutrients [41]. Within the metagenome dataset, the nitrogen-fixing order Nostocales dominated the Cyanobacteriota community, aligning with previous studies [5]. In the active microbiome, Nostocales maintained this strict dominance at the higher-elevation locations (sites 2 and 3; Fig. 3B).

The significant differences at the phylum level between sites in active and passive microbiomes are also supported by a high number of differentially abundant OTUs in pairwise comparisons between sites. Low- and middle-elevation sites demonstrated the highest number of significantly different OTUs. In contrast, sites 2 and 3 had fewer differentially abundant OTUs, potentially due to the general similarity between these experimental sites.

The additional water and nutrient supply had a limited impact on community composition at the experimental sites in October 2022. This might indicate relative compositional stability at the phylum level, in addition to the limited duration of resource enrichment to substantially alter established communities. Nutrient addition generally yielded the highest number of differentially abundant OTUs in the active microbiome in comparison to control and water treatment in our study. Nevertheless, water availability is considered one of the factors influencing biocrust biodiversity and gene expression [42–43].

Soil temperature data indicate that December 2022 was the coldest month at site 1, likely due to insufficient snow cover [21]. As snow accumulates, a thick snowpack insulates biocrusts from rapid temperature fluctuations and sustains basal activity [21], while reducing light penetration [44] and delaying external nutrient inputs until snowmelt [45]. Following this overwintering period, the sub-nivean taxonomic profiles from March 2023 demonstrate that Arctic winter extremes significantly restructure the active bacterial microbiome, eliminating all active shifts induced by late-summer and mid-autumn treatments. These shifts align with the specialised microbial dynamics previously observed in deep alpine and tundra snowpacks [46].

### Nitrogen transformation by active and passive microbiome

Nitrogen is one of the most important elements for all living organisms due to its presence in nucleic acids and proteins, and six distinct processes enable its transformation in soil [18]. Because polar regions remain largely isolated from anthropogenic nitrogen inputs, they offer a unique opportunity to study baseline nitrogen cycling in soils [47]. By functionally annotating these pathways across the elevation gradient, we identified spatially distinct survival strategies within the biocrusts. Furthermore, utilizing metatranscriptomics allowed us to capture immediate, active shifts in biogeochemical cycling, providing a real-time perspective that metagenomic profiling of metabolic potential alone cannot offer [48].

In August 2022, at low elevation, in the presence of a sufficient amount of organic compounds, the active bacterial biocrust community consumes soil nitrogen via nitrate/nitrite reduction and ammonification. In contrast, resource-depleted high-elevation biocrusts must operate as autotrophic and diazotrophic communities and fix dinitrogen (N_2_) from the atmosphere. [49] show that recently deglaciated early successional stage soils affected by low temperatures and short growing seasons require time to accumulate nitrogen in soil. This dynamic is consistent with the diazotrophic nature of High Arctic soils in succession [6] and supports the recent findings that the relative abundance and functional capacity of key photoautotrophs in Arctic biocrusts are dependent on the local climate and edaphic factors changing along the elevation gradients [50]. Interestingly, denitrification processes (*nirKS, norBC*) are also active at the high elevations, indicating localised zones of gaseous nitrogen-containing compounds (nitric oxide and nitrous oxide) loss. Nitrous oxide (N_2_O) is a greenhouse gas, and its emissions were described in permafrost-affected soils [51–52].

After one growing season with the addition of water and nutrients, in October 2022, most of the nitrogen conversion-related processes had the highest activity after water or nutrient treatment. Nitrogen fixation had the highest activity in control samples, however, samples after water and nutrient treatments also had similarly high values. The nitrification process was incomplete, and expression of a*moCAB* and *hao* was weak or not detected in sites 2 and 3. The presence of an active denitrification process in site 3 may indicate a potential loss of gaseous nitrogen compounds to the atmosphere.

In March 2023, after short-term treatment and overwintering, the effect of additional water and nutrients on enzyme expression prevailed, which may be linked to gene expression after water treatment in October 2022 before the biocrusts were completely frozen at the beginning of December. The *hao* expression at site 1 remained undetectable, following the trend from site 1 in October 2022.

### Active processes in polar biocrusts

In the active microbiome in August 2022, a potential functional separation between the low-elevation site 1 and two higher-elevation sites was revealed. Site 1 showed enrichment of transcripts associated with oxidative stress protection, DNA repair, and cellular maintenance, potentially reflecting responses to environmental stress. The enrichment of functions related to cell protection against reactive oxygen species may indicate the sensitivity of the active bacterial biocrust community to desiccation [56]. In contrast, sites 2 and 3 showed enrichment of transcripts associated with nutrient acquisition and primary production, both essential for biocrust functioning in nutrient-limited environments [10, 54]. The limited functional differentiation between these sites further suggests similar environmental constraints at higher elevations.

Following water and nutrient treatment in October 2022, functional responses differed among sites, suggesting that local environmental conditions may modulate microbial responses to nutrient availability. At site 1 in control samples, bacterial sporulation is commonly associated with nutrient limitation and environmental stress and may reflect stress-related survival strategies [55]. At site 2, nutrient treatment was associated with enrichment of carbohydrate and cobalamin metabolism, and amino acid biosynthesis, suggesting a shift towards biosynthetic functions under increased resource availability. Similar short-term changes in microbial transcriptional profiles following nitrogen enrichment have been reported in forest soils [56].

By March 2023, biocrusts remained frozen beneath snow and ice, suggesting that treatment-associated transcriptional differences at site 1 may reflect residual effects of previous resource treatments rather than immediate responses, although seasonal variation and freezing conditions could also contribute to the observed transcriptional profiles [57–58].

## Conclusion

This study highlighted how different environmental conditions along the elevation gradient may affect the compositional structure and functional variability of polar biocrust communities. Moreover, it shows how High Arctic biocrust communities are susceptible to climate changes, including diminishing snow and ice cover, nutrient availability, temperature, and precipitation. The active and passive microbiomes demonstrated differences not only in taxonomic composition but also in nitrogen cycling. The functional profiles of the active microbiome demonstrated adaptation of bacterial communities to microclimate conditions. Overall, the combination of field ecophysiological studies with metagenomic and metatranscriptomic approaches is beneficial for understanding survival strategies of polar bacterial biocrust communities.

## Acknowledgements

The authors would like to thank Mgr. Oleksandr Bren PhD, PNDr. Jana Kvíderová PhD, and Luka Springer for valuable advice, multiple methodology discussions and feedback, and the Czech Arctic Research Station of the University of South Bohemia in České Budějovice for providing their facilities in Svalbard. The ChatCPT-6 tool was used for language and R code improvement, sorting large datasets, and the outputs were thoroughly reviewed. The Galaxy server used for some calculations is partly funded by the German Federal Ministry of Education and Research BMBF grant 031 A538A de.NBI-RBC and the Ministry of Science, Research and the Arts Baden-Württemberg (MWK) within the framework of LIBIS/de.NBI Freiburg.

## Author contributions

Anastasiia Kolomiiets (Formal Analysis, Data Curation, Visualization, Writing—original draft, Writing—review & editing), Eva Hejduková (Project Administration, Data Curation, Visualization, Writing—review & editing), Ekaterina Pushkareva (Project Administration, Data Curation, Writing—review & editing), Josef Elster (Conceptualization, Funding acquisition, Project Administration, Supervision, Writing—original draft, Writing—review & editing), Burkhard Becker (Conceptualization, Funding acquisition, Project Administration, Resources, Supervision, Writing—original draft, Writing—review & editing).

## Data availability

Sequences were deposited in the Sequence Read Archive (SRA) under the projects PRJNA1124630 and PRJNA1172564 for metagenomics and metatranscriptomics, respectively. The data underlying this article are available in the Zenodo Repository at https://10.5281/zenodo.23808824.

