## Supplemental Files p.1 for "Water and Nutrient Inputs Shape Arctic Biocrust Bacterial Communities in Svalbard"

*Corresponding Authors

### Contents


Tab. S1. The modified BBM used in the biocrust nutrient treatment

Fig. S1. The PCoA of microbial diversity in August 2022 (elevation gradient)

Table. S2. Comparison of the bacterial community composition (metagenome, August 2022)

Table S3. Comparison of the cyanobacterial community composition (metatranscriptome, August 2022)

Table S4. Comparison of the cyanobacterial community composition (metagenome, August 2022)

Table S5. Comparison of the cyanobacterial community composition (metatranscriptome, August 2022)

Fig. S2. The PCoA of microbial diversity in October 2022 (treatments)

Fig. S3. The PCoA of microbial diversity in March 2023 (treatments)

Table S6. Comparison of the bacterial community composition (metatranscriptome, March 2023)

Tables S7–S18. Differentially abundant OTUs in active microbiome in August 2022, October 2022, and March 2023 (separate Excel file)

Fig. S4. Detailed nitrogen metabolism scheme

Fig. S5. Nitrogen cycle in August 2022 (metagenome/metatranscriptome; elevation gradient)

Fig. S6. Nitrogen cycle in October 2022 (metatranscriptome; treatment)

Fig. S7. Nitrogen cycle in March 2023 (metatranscriptome; treatment)

Fig. S8. Significantly different nitrogen cycle enzymes in August 2022 (metagenome/metatranscriptome)

Fig. S9. Significantly different nitrogen cycle enzymes in October 2022 (metatranscriptome, treatments)

Fig. S10. Significantly different nitrogen cycle enzymes in March 2023 (metatranscriptome, treatments)

Table S19. Summary of the differentially abundant features in active microbiome (August 2022, site 1 vs site 2)

Table S20. Summary of the differentially abundant features in active microbiome (August 2022, site 1 vs site 3)

Table S21. Summary of the differentially abundant features in active microbiome (August 2022, site 2 vs site 3)

Table S22. Summary of the differentially abundant features in active microbiome (October 2022, site 1, control vs water)

Table S23. Summary of the differentially abundant features in active microbiome (October 2022, site 1, control vs nutrients)

Table S24. Summary of the differentially abundant features in active microbiome (October 2022, site 1, water vs nutrients)

Table S25. Summary of the differentially abundant features in active microbiome (October 2022, site 2, control vs water)

Table S26. Summary of the differentially abundant features in active microbiome (October 2022, site 2, control vs nutrients)

Table S27. Summary of the differentially abundant features in active microbiome (October 2022, site 2, water vs nutrients)

Table S28. Summary of the differentially abundant features in active microbiome (October 2022, site 3, water vs nutrients)

Table S29. Summary of the differentially abundant features in active microbiome (March 2023, site 1, control vs water)

Table S30. Summary of the differentially abundant features in active microbiome (March 2023, site 1, control vs nutrients)

Table S31. Summary of the differentially abundant features in active microbiome (March 2023, site 1, water vs nutrients)

Table S1. The modified BBM used in the biocrust nutrient treatment.

| **Treatments** | **Nitrogen ($NaNO_3$ + $Ca(NO_3)*2H_2O$), g** | **Phosphorus ($K_2HPO_4$ + $KH_2PO_4$), g** | **Potassium ($K_2HPO_4$ + $KH_2PO_4$), g** | **Glucose, mg** | **Beef extract, mg** | **Yeast extract, mg** |
| --- | --- | --- | --- | --- | --- | --- |
| **1 L of media** | 4,12 | 5,321 | 30 | 500 | 100 | 100 |
| **20 mL media** | 0.041 | 0,053 | 0,3 | 0.01 | 0.002 | 0.002 |
| **2 x 20 mL of media per season** | 0,082 | 0,106 | 0,6 | 0.02 | 0.004 | 0.004 |

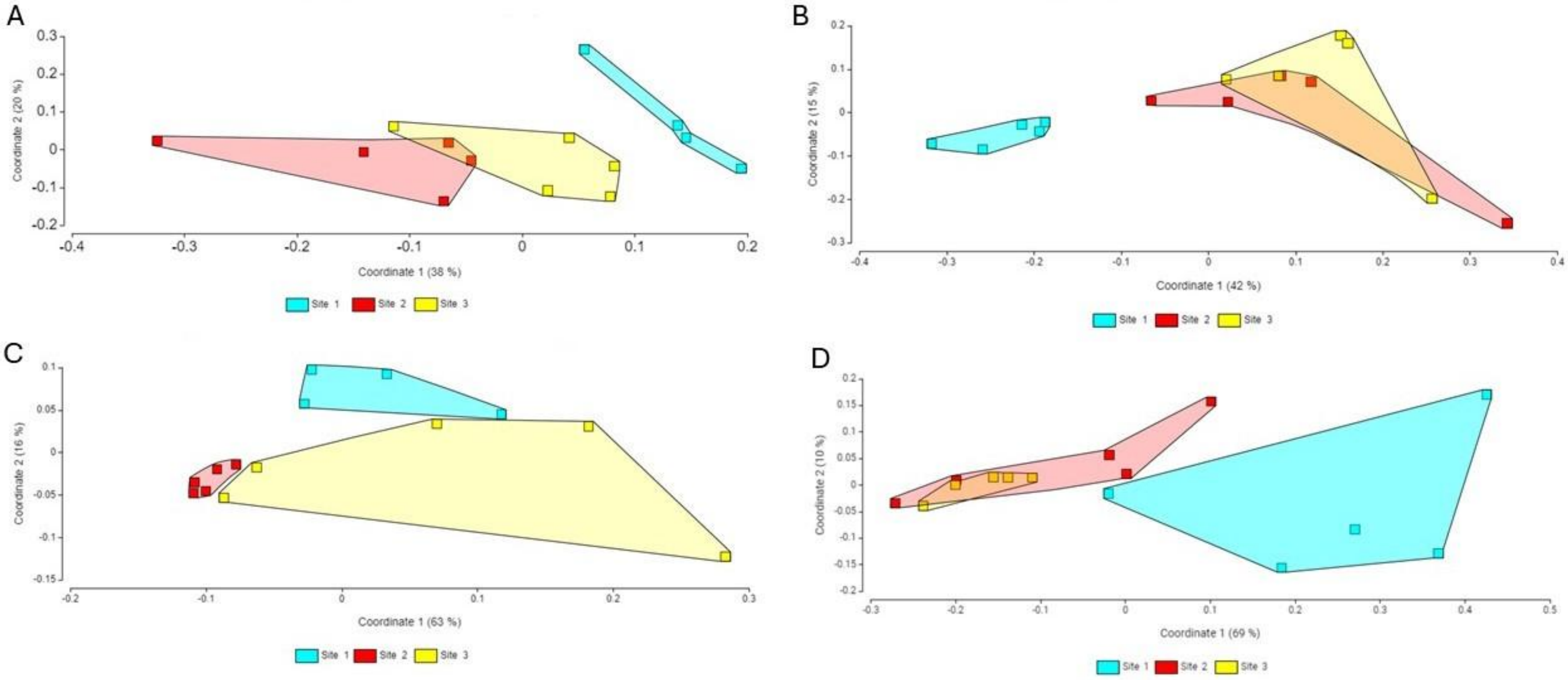


Fig. S1. The PCoA of biocrust microbial diversity in August 2022 in: (A) passive and (B) active bacterial microbiome; (C) passive and (D) active cyanobacterial microbiome

Table S2. Comparison of the bacterial community composition across sites in the metagenome in August 2022 ($p_{adj} \leq .05$ for significantly different taxa).

| Taxa | $p_{value}$ | Site 1 - Site 2, $p_{adj}$ | Site 1 - Site 3, $p_{adj}$ | Site 2 - Site 3, $p_{adj}$ |
| --- | --- | --- | --- | --- |
| Pseudomonadota | 0.2276 | - | - | - |
| Actinomycetota | **0.0122** | **0.009** | 0.138 | 0.206 |
| Planctomycetota | **0.0324** | 0.072 | **0.040** | 0.621 |
| Acidobacteriota | **0.0063** | **0.004** | 0.135 | 0.138 |
| Bacteroidota | 0.2753 | - | - | - |
| Cyanobacteriota | **0.0226** | **0.027** | 0.572 | 0.060 |
| Myxococcota | 0.9324 | - | - | - |
| Verrucomicrobiota | 0.8106 | - | - | - |
| Bacillota | **0.0068** | **0.007** | **0.035** | 0.437 |
| Gemmatimonadota | 0.09 | - | - | - |
| Thermodesulfobacteriota | 0.3679 | - | - | - |
| Vulcanimicrobiota | 0.1013 | - | - | - |
| Armatimonadota | 0.3679 | - | - | - |

Table S3. Comparison of the bacterial community composition across sites in the metatranscriptome dataset in August 2022 ($p_{adj} \leq .05$ for significantly different taxa).

| Taxa | $p_{value}$ | Site 1 - Site 2, $p_{adj}$ | Site 1 - Site 3, $p_{adj}$ | Site 2 - Site 3, $p_{adj}$ |
| --- | --- | --- | --- | --- |
| Pseudomonadota | **0.042** | **0.049** | 0.099 | 0.572 |
| Actinomycetota | **0.013** | **0.027** | **0.020** | 0.888 |
| Planctomycetota | 0.403 | - | - | - |
| Acidobacteriota | **0.024** | 0.051 | **0.033** | 0.671 |
| Bacteroidota | 0.970 | - | - | - |
| Cyanobacteriota | 0.054 | - | - | - |
| Myxococcota | 0.878 | - | - | - |
| Verrucomicrobiota | 0.286 | - | - | - |
| Bacillota | 0.075 | - | - | - |
| Thermodesulfobacteriota | **0.025** | **0.031** | 0.063 | 0.593 |
| Vulcanimicrobiota | **0.047** | 0.110 | 0.053 | 0.559 |
| Armatimonadota | 0.117 | - | - | - |
| Chloroflexota | **0.016** | **0.016** | 0.069 | 0.425 |

Table S4. Comparison of cyanobacterial community composition across sites in the metagenome dataset in August 2022 ($p_{adj} \leq .05$ for significantly different taxa).

| **Taxa** | **$p_{value}$** | **Site 1 - Site 2, $p_{adj}$** | **Site 1 - Site 3, $p_{adj}$** | **Site 2 - Site 3, $p_{adj}$** |
| --- | --- | --- | --- | --- |
| Nostocales | **0.024** | 0.051 | 0.671 | **0.033** |
| Oscillatoriales | **0.007** | **0.035** | 0.437 | **0.007** |
| Pseudanabaenales | 0.3845 | - | - | - |
| Coleofasciculales | 0.3405 | - | - | - |
| Acaryochloridales | 0.1226 | - | - | - |
| Synechococcales | **0.049** | 0.085 | 0.888 | 0.060 |
| Leptolyngbyales | **0.025** | **0.040** | 0.777 | **0.043** |
| Nodosilineales | 0.3168 | - | - | - |
| Oculatellales | 0.9798 | - | - | - |
| Chroococcidiopsidales | **0.006** | **0.004** | 0.135 | 0.138 |
| Chroococcales | **0.009** | **0.020** | 0.724 | **0.014** |
| Pleurocapsales | 0.2662 | - | - | - |
| Gloeobacterales | **0.024** | **0.033** | 0.671 | 0.051 |
| Gomontiellales | **0.023** | 0.155 | 0.273 | **0.019** |
| Geitlerinematales | 0.1173 | - | - | - |

Table S5. Comparison of the cyanobacterial community composition across sites in the metatranscriptome dataset in August 2022 ($p_{adj} \leq .05$ for significantly different taxa).

| Taxa | $p_{value}$ | Site 1 - Site 2, $p_{adj}$ | Site 1 - Site 3, $p_{adj}$ | Site 2 - Site 3, $p_{adj}$ |
| --- | --- | --- | --- | --- |
| Gomontiellales | **0.007** | **0.012** | **0.018** | 0.719 |
| Chroococcidiopsidales | **0.008** | **0.024** | **0.011** | 0.621 |
| Leptolyngbyales | 0.065 | - | - | - |
| Coleofasciculales | 0.108 | - | - | - |
| Nodosilineales | 0.206 | - | - | - |
| Oscillatoriales | **0.015** | 0.180 | **0.011** | 0.179 |
| Pseudanabaenales | 0.230 | - | - | - |
| Oculatellales | 0.266 | - | - | - |
| Nostocales | **0.021** | 0.135 | **0.017** | 0.289 |
| Geitlerinematales | **0.032** | **0.034** | 0.069 | 1.000 |
| Acaryochloridales | **0.037** | **0.032** | 0.300 | 0.194 |
| Gloeobacterales | 0.270 | - | - | - |
| Pleurocapsales | 0.380 | - | - | - |
| Chroococcales | 0.482 | - | - | - |
| Synechococcales | 0.763 | - | - | - |

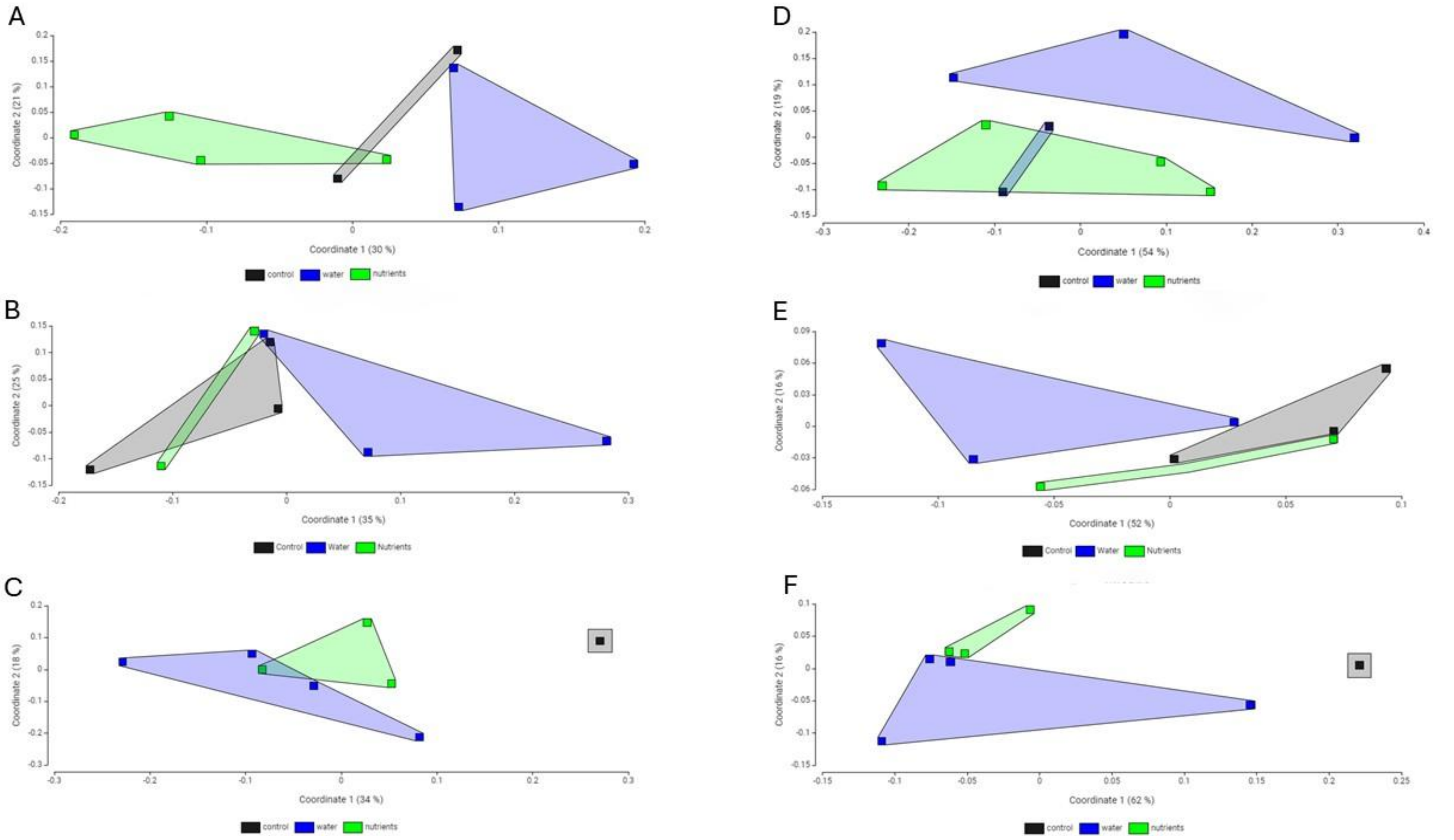


Fig. S2. The PCoA of the active bacterial microbiome in October 2022: (A) site 1, (B) site 2, (C) site 3; active cyanobacterial microbiome in October 2022: (D) site 1, (E) site 2, (F) site 3.

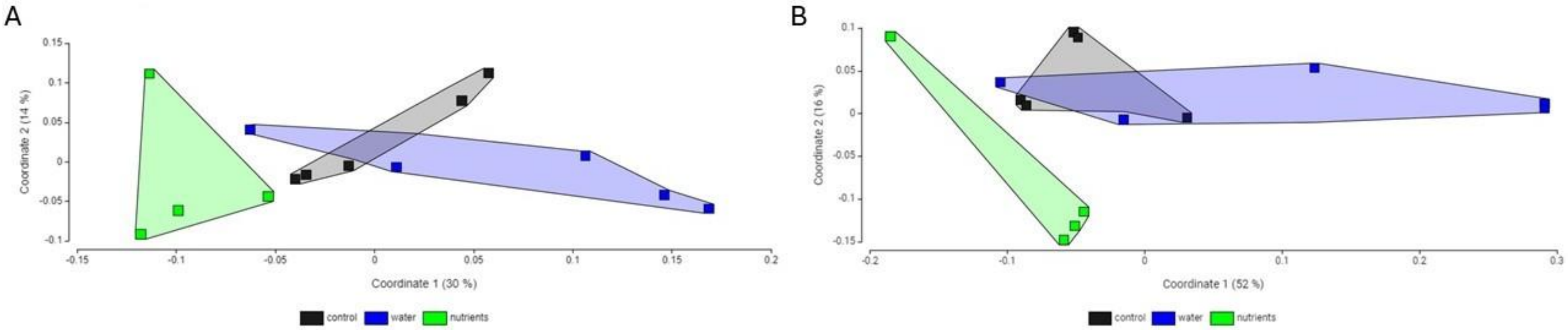


Fig. S3. The PCoA of active (A) bacterial and (B) cyanobacterial microbiomes in site 1 in March 2023.

Table S6. Comparison of bacterial community composition across different experimental treatments in the metatranscriptome dataset in March 2023 ($p_{adj} \leq .05$ for significantly different taxa).

| Taxa | $p_{value}$ | Control - Water, $p_{adj}$ | Control - Nutrients, $p_{adj}$ | Water - Nutrients, $p_{adj}$ |
| --- | --- | --- | --- | --- |
| Bacteroidota | **0.013** | 0.226 | 0.108 | **0.010** |
| Cyanobacteriota | 0.095 | - | - | - |
| Pseudomonadota | 0.137 | - | - | - |
| Acidobacteriota | **0.015** | 0.290 | 0.092 | **0.012** |
| Verrucomicrobiota | **0.016** | 0.597 | **0.037** | **0.018** |
| Myxococcota | **0.017** | 0.705 | **0.031** | **0.023** |
| Actinomycetota | 0.176 | - | - | - |
| Armatimonadota | 0.287 | - | - | - |
| Bacillota | 0.295 | - | - | - |
| Thermodesulfobacteriota | **0.034** | 0.938 | **0.036** | 0.059 |
| Chloroflexota | **0.044** | 0.333 | **0.038** | 0.172 |
| Planctomycetota | 0.445 | - | - | - |

Tables S7 – S18. Differentially abundant OTUs in the active microbiome in August 2022, October 2022, and March 2023 (due to the large size of the tables, supplementary material is provided online separately).

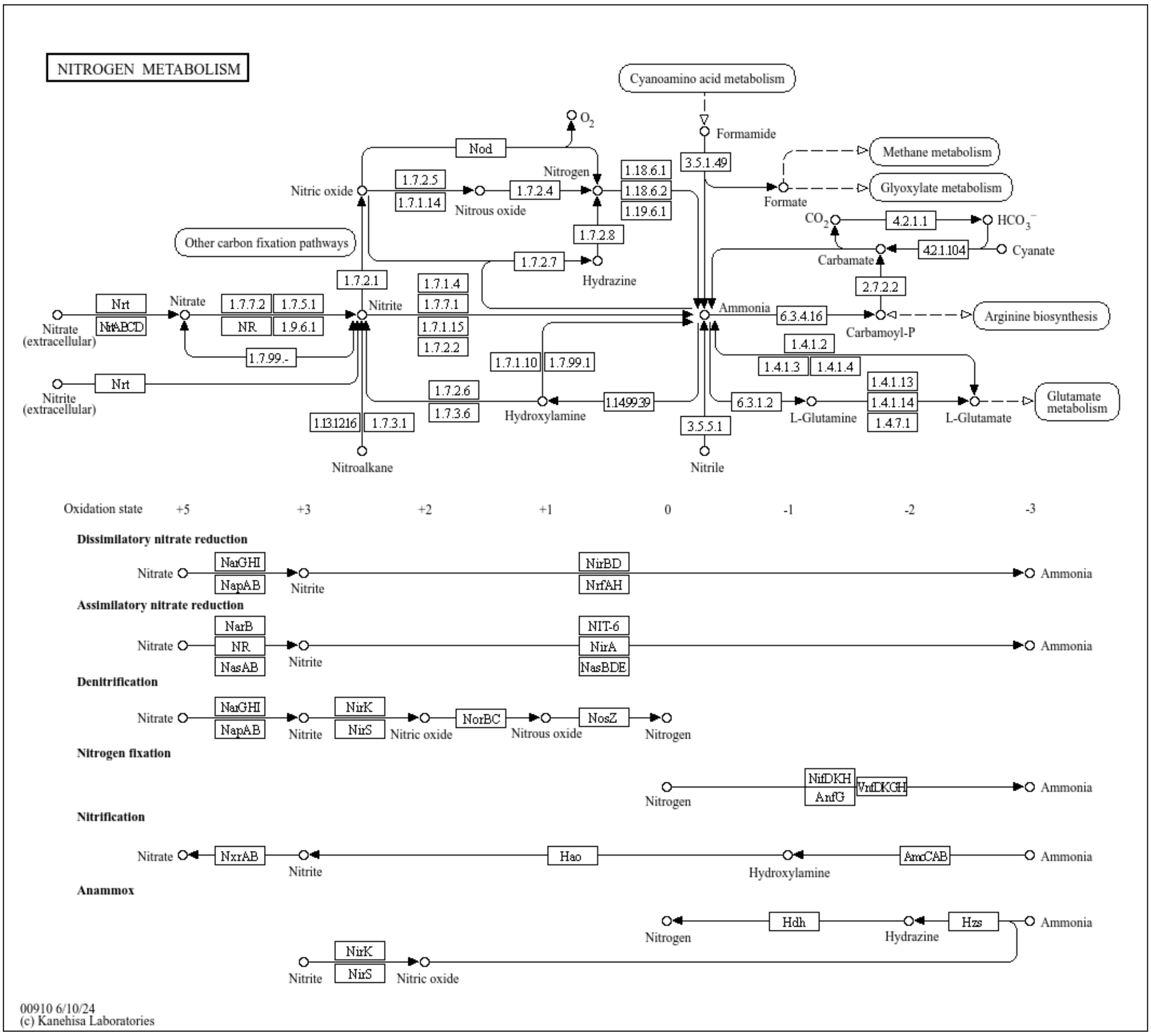


Fig. S4. Detailed nitrogen metabolism scheme.

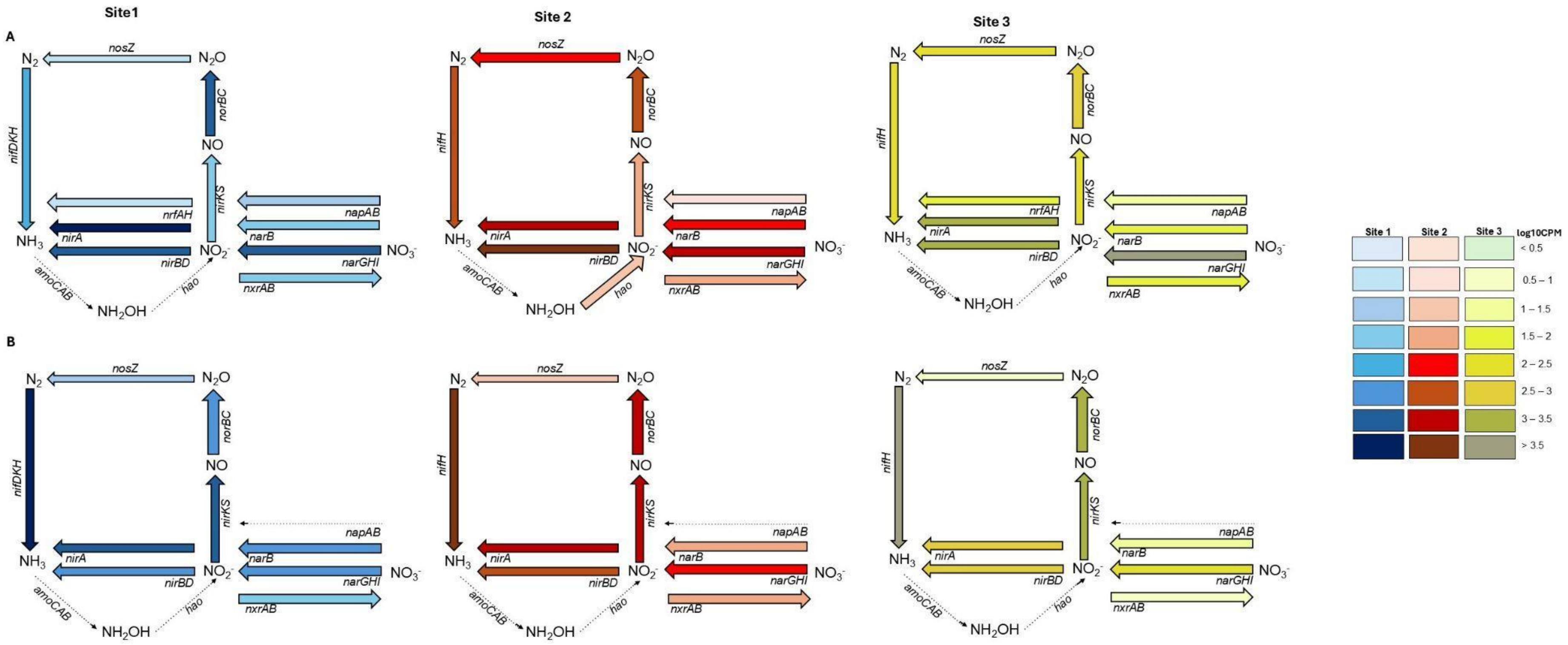


Fig. S5. Nitrogen cycle driven by bacterial microbiome in August 2022: (A) metagenome, (B) metatranscriptome.

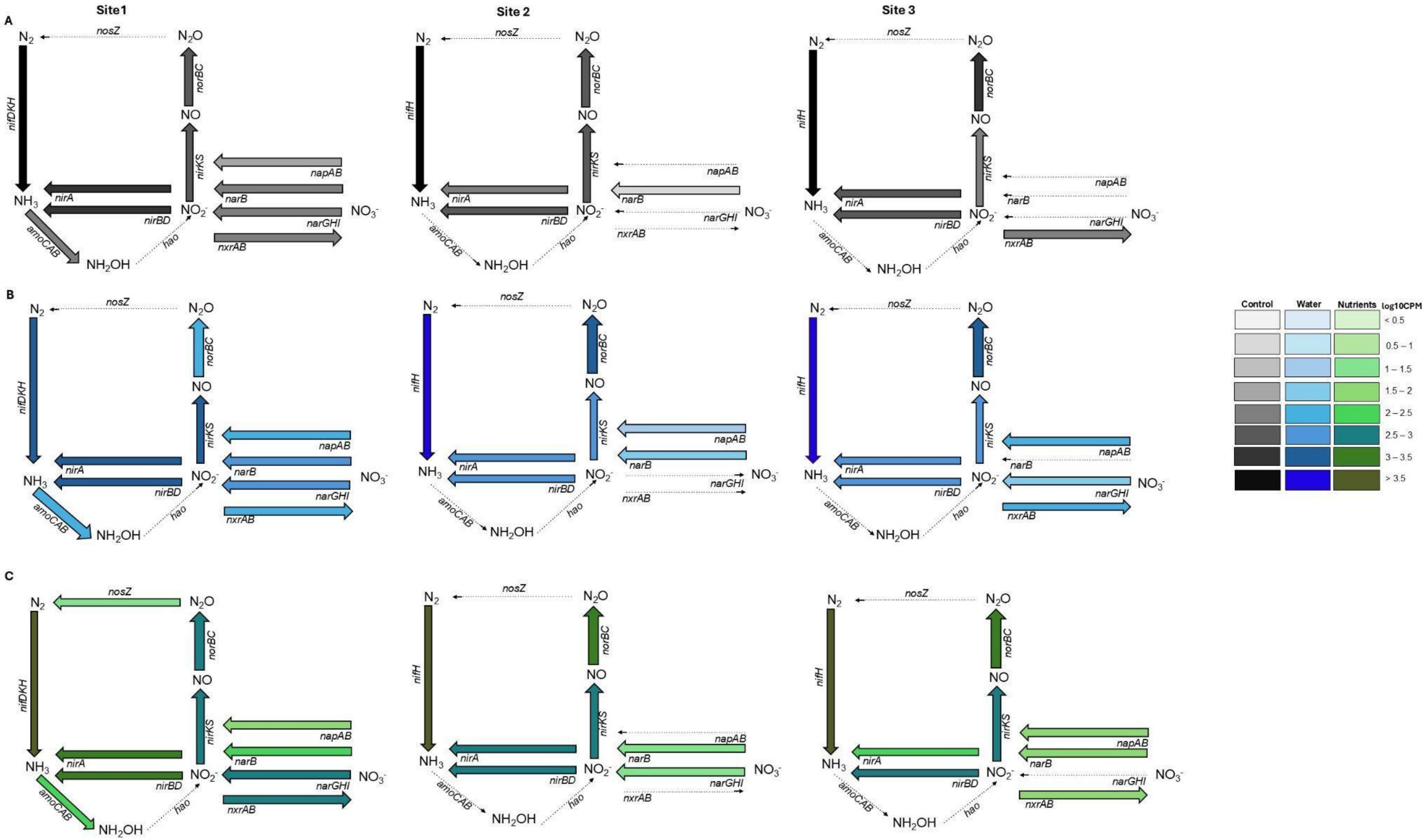


Fig. S6. Nitrogen cycle driven by active bacterial microbiome in October 2022: (A) control samples, (B) water treatment, (C) nutrient treatment.

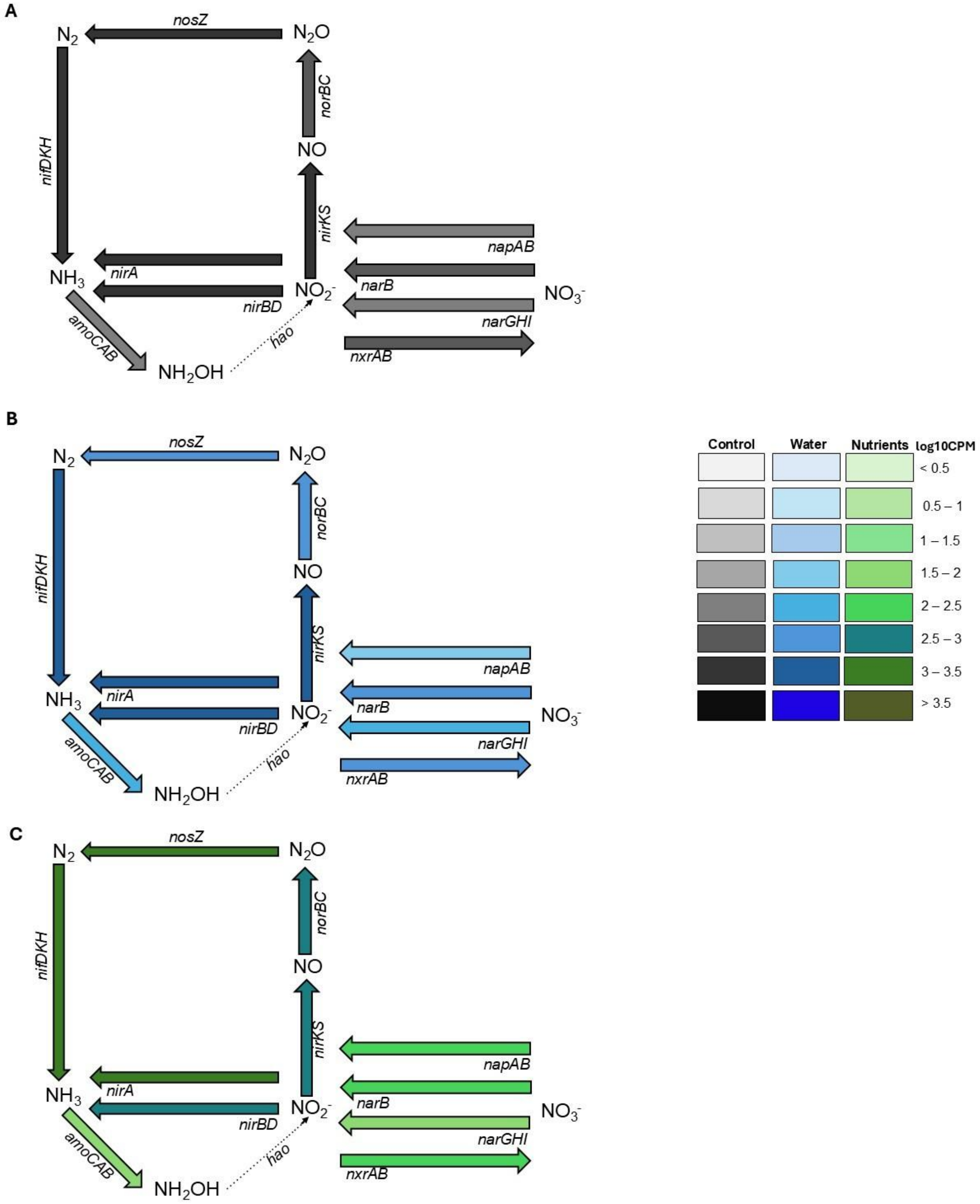


Fig S7. Nitrogen cycle driven by active bacterial microbiome in March 2023: (A) control samples, (B) water treatment, (C) nutrient treatment.

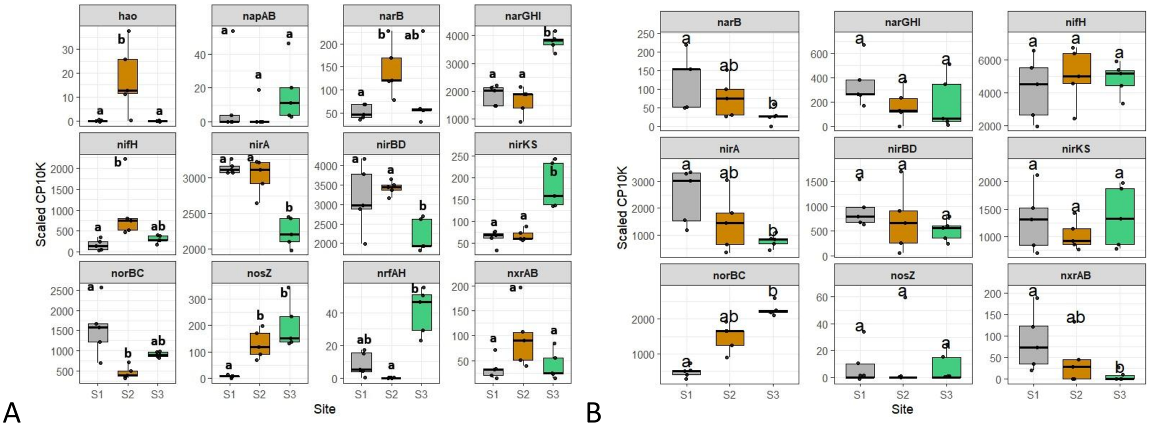


Fig. S8. Significantly different enzymes ($p_{adj} \leq .05$) in bacterial microbiome nitrogen cycle along the elevation gradient in August 2022: (A) metagenome; (B) metatranscriptome.

A

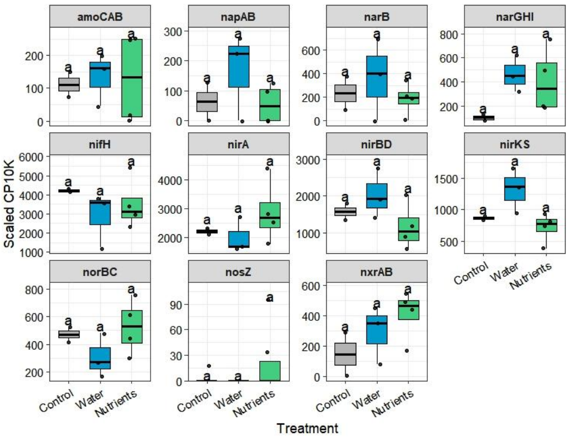


B

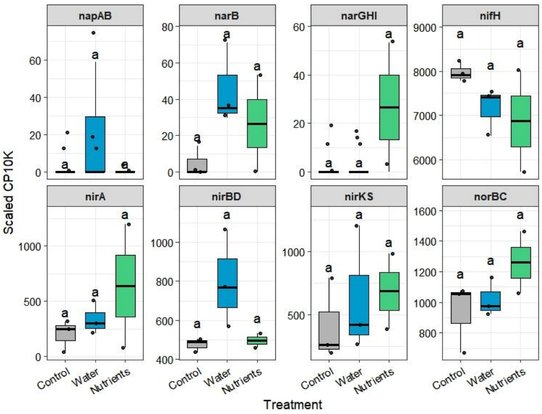


C

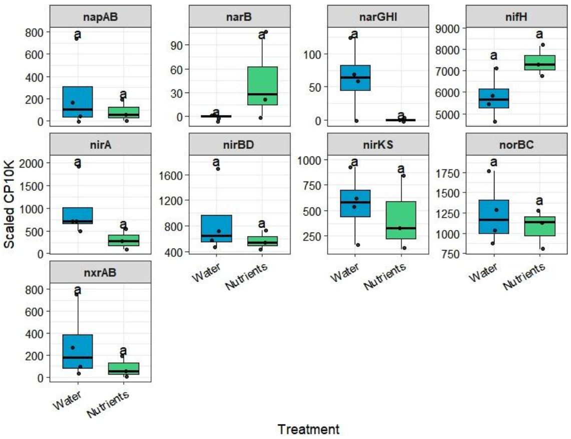


Fig. S9. Significantly different enzymes ($p_{adj} \leq .05$) in active bacterial microbiome nitrogen cycle after treatments in October 2022: (A) site 1; (B) site 2; (C) site 3.

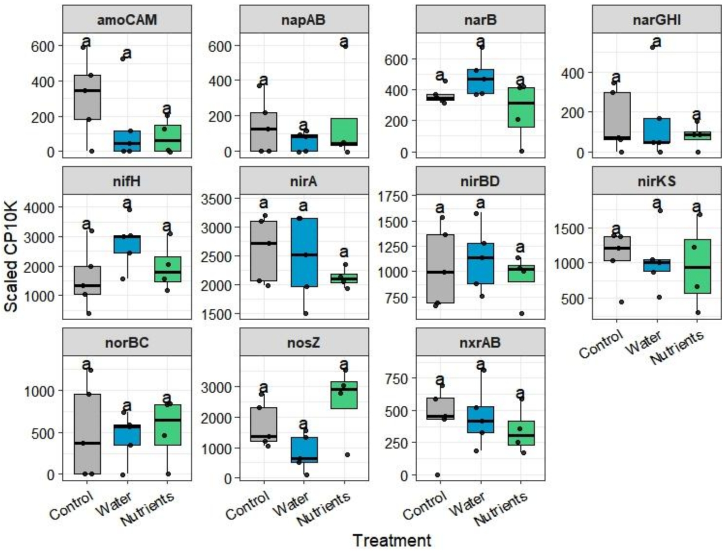


Fig. S10. Significantly different enzymes ($p_{adj} \leq .05$) in active bacterial microbiome nitrogen cycle after treatments in March 2023, site 1.

Table S19. Summary of the differentially abundant features between the active microbiomes of sites 1 and 2 in August 2022 (OVER-tag – enriched contrast; UNDER-tag – enriched reference)

| Functional category | Enriched features | Direction / enriched site |
| --- | --- | --- |
| Quorum sensing / cell-cell communication | quorum sensing | UNDER / Site 1 |
| Cell envelope-associated processes | Cell envelope-related transcriptional attenuator; C-terminal binding-module, SLH-like, of glucodextranase; signal peptide peptidase SppA, 36K type; alanine racemase activity; Catalyzes the interconversion of L-alanine and D-alanine; COG0624 Acetylornithine deacetylase / Succinyl-diaminopimelate desuccinylase and related | UNDER / Site 1 |
| Metal-sulfur cluster / metal cofactor metabolism | metal-sulfur cluster biosynthetic enzyme; 2Fe-2S-binding domain; cobaltochelatase CobN subunit; copper ion binding protein | UNDER / Site 1 |
| Electron transport / respiratory metabolism | electron transport chain; proton-translocating NADH-quinone oxidoreductase, chain L; component of the pyruvate dehydrogenase complex | UNDER / Site 1 |
| Catalase / oxidative stress protection | Catalase; serves to protect cells from the toxic effects of hydrogen peroxide | UNDER / Site 1 |
| Glutathione-related detoxification | glutathione s-transferase | UNDER / Site 1 |
| DNA repair / helicases / exonucleases | ATP-dependent helicase HrpA; RecB family exonuclease; Belongs to the helicase family, UvrD subfamily; UvrD-like helicase C-terminal domain | UNDER / Site 1 |
| Glycosyl transfer / glucuronidation | flavonoid glucuronidation; glucuronosyltransferase activity; Glycosyl transferase; glycosyl transferase; UDPGT is of major importance in the conjugation and subsequent elimination of potentially toxic xenobiotics and endogenous compounds | UNDER / Site 1 |
| Secondary metabolism / chorismate–isochorismate-related functions | isochorismate synthase activity; isochorismate synthase; Isochorismate synthase; chorismate binding enzyme | UNDER / Site 1 |
| Lipid / membrane-related metabolism | glycerol-3-phosphate O-acyltransferase activity; Acetyl-CoA carboxylase, central region; Phosphatidylinositol; phosphatidylinositol kinase activity; propanoyl-CoA C-acyltransferase activity | UNDER / Site 1 |
| Proteolysis / intracellular degradation | Intracellular protease; Trypsin-like peptidase domain; Fungalysin/Thermolysin Propeptide Motif | UNDER / Site 1 |
| Nitrogen-related processes | The key enzymatic reactions in nitrogen fixation are catalyzed by the nitrogenase complex | OVER / Site 2 |
| Ammonium transport | ammonium transporter | OVER / Site 2 |
| Phosphate acquisition / phosphate transport | phosphate ion binding; Part of the ABC transporter complex PstSACB involved in phosphate import; Phosphate transporter | OVER / Site 2 |
| ABC / substrate transport systems | ABC-type sugar transport system periplasmic component; PBP superfamily domain; ABC-type polar amino acid transport system ATPase component | OVER / Site 2 |
| Chemotaxis / environmental | chemotaxis | OVER / Site 2 |

| | | |
| --- | --- | --- |
| sensing | | |
| Fatty acid biosynthesis and modification | fatty acid hydroxylase; Fatty acid hydroxylase superfamily; Carrier of the growing fatty acid chain in fatty acid biosynthesis; fatty acid biosynthetic process; Necessary for the introduction of cis unsaturation into fatty acids | OVER / Site 2 |
| Cytochrome-mediated electron transfer / respiratory chain | Cytochrome c1; Cytochrome c-1; Planctomycete cytochrome C; electron transporter, transferring electrons within CoQH2-cytochrome c reductase complex activity | OVER / Site 2 |
| Carbohydrate metabolism / carbohydrate binding | cellulose binding; This protein plays a role in synthesis of starch; Glycoside hydrolase family 16; Pyrophosphate-energized vacuolar membrane proton; H-translocating pyrophosphatase | OVER / Site 2 |
| Amino acid biosynthesis / metabolism | Tryptophan synthase; tryptophan synthase; Histidinol phosphatase and related hydrolases of the PHP family; Acetolactate synthase, small subunit | OVER / Site 2 |
| Iron binding / redox-related enzymes | iron ion binding; F420-dependent oxidoreductase, MSMEG_2906 family | OVER / Site 2 |
| Aromatic compound degradation | COG4638 Phenylpropionate dioxygenase and related ring-hydroxylating dioxygenases, large terminal subunit; phenylpropionate dioxygenase and related ring-hydroxylating dioxygenases large terminal subunit; acetone carboxylase, alpha subunit; Alkane 1-monooxygenase | OVER / Site 2 |
| Transcription / regulation | transcription regulator activity; Transcription factor | OVER / Site 2 |
| Cell envelope organization | cell envelope organization; Involved in the biosynthesis of osmoregulated periplasmic glucans | OVER / Site 2 |
| Carbon fixation / photosynthesis-related annotation | Ribulose bisphosphate carboxylase, small chain; Bacteriochlorophyll chlorophyll | OVER / Site 2 |

Table S20. Summary of the differentially abundant features between the active microbiomes of sites 1 and 3 in August 2022 (OVER-tag – enriched contrast; UNDER-tag – enriched reference).

| Functional category | Enriched features | Direction / enriched site |
| --- | --- | --- |
| Quorum sensing / cell-cell communication | quorum sensing | UNDER / Site 1 |
| Cell envelope-associated regulation / cell wall-related metabolism | Cell envelope-related transcriptional attenuator; Catalyzes the hydrolysis of N-succinyl-L,L-diaminopimelic acid; succinyl-diaminopimelate desuccinylase activity; COG0624 Acetylornithine deacetylase Succinyl-diaminopimelate desuccinylase and related | UNDER / Site 1 |
| One-carbon / folate metabolism | Methylenetetrahydrofolate reductase | UNDER / Site 1 |
| Acetyltransferase / protein modification | COG1670 acetyltransferases, including N-acetylases of ribosomal proteins; Belongs to the acetyltransferase family. ArgA subfamily; methione N-acyltransferase activity | UNDER / Site 1 |
| Transcriptional regulation | Transcriptional regulator, TraR DksA family | UNDER / Site 1 |
| Electron transport / respiratory metabolism | Electron transport chain | UNDER / Site 1 |
| Proteolysis / hydrolase activity | Intracellular protease; Trypsin-like peptidase domain; hydrolase; Diadenosine tetraphosphate hydrolase and other HIT family hydrolases | UNDER / Site 1 |
| DNA topology / DNA maintenance / helicases | DNA Topoisomerase; ATP-dependent helicase | UNDER / Site 1 |
| Central carbon metabolism | Phosphoenolpyruvate carboxykinase C-terminal P-loop domain | UNDER / Site 1 |
| Amino acid biosynthesis / tryptophan pathway | Part of a heterotetrameric complex that catalyzes the two-step biosynthesis of anthranilate | UNDER / Site 1 |
| Cofactor / NAD-related metabolism | Catalyzes the synthesis of beta-nicotinate D-ribonucleotide from nicotinate and 5-phospho-D-ribose 1-phosphate; nicotinate phosphoribosyltransferase activity | UNDER / Site 1 |
| Redox / detoxification | glutathione s-transferase; Thioredoxin-like | UNDER / Site 1 |
| Metal binding / metal cofactor metabolism | copper ion binding protein; cobaltochelatase CobN subunit | UNDER / Site 1 |
| Glycosyl transfer | glycosyl transferase | UNDER / Site 1 |
| Translation / ribosomal function | ribosomal protein l17 | OVER / Site 3 |
| Lipid metabolism / acyl-CoA / lipase activity | Long-chain acyl-CoA; PFAM GDSL-like Lipase Acylhydrolase | OVER / Site 3 |
| Nitroreductase / redox enzymes | Nitroreductase | OVER / Site 3 |
| Chlorophyll / tetrapyrrole-related metabolism | magnesium protoporphyrin O-methyltransferase; Belongs to the NifH BchL ChlL family | OVER / Site 3 |
| Secretion / hemolysin-associated | Hemolysin activation secretion protein; hemolysin activation secretion protein | OVER / Site 3 |

| | | |
|---|---|---|
| proteins | | |
| ABC transport / resistance-associated transport | Daunorubicin resistance ABC transporter ATP-binding subunit | OVER / Site 3 |
| Structural repeat domains | Parallel beta-helix repeats | OVER / Site 3 |
| Toxic anion resistance | Toxic anion resistance protein TelA; Toxic anion resistance | OVER / Site 3 |
| Respiratory chain / NADH dehydrogenase | Core subunit of the mitochondrial membrane respiratory chain NADH dehydrogenase / Complex I | OVER / Site 3 |
| Thioredoxin / disulfide-related redox function | DSBA-like thioredoxin domain | OVER / Site 3 |
| Alcohol dehydrogenase / iron-dependent redox metabolism | Iron-containing alcohol dehydrogenase | OVER / Site 3 |
| Transcriptional regulation / AAA-type regulators | Transcriptional regulators containing an AAA-type ATPase domain and a DNA-binding domain | OVER / Site 3 |
| DNA recombination control | negative regulation of DNA recombination | OVER / Site 3 |
| Signal transduction / EAL-domain proteins | signal transduction protein containing sensor and EAL; CSS motif domain associated with EAL | OVER / Site 3 |
| Mobile genetic elements | COG3335 Transposase and inactivated derivatives | OVER / Site 3 |

Table S21. Summary of the differentially abundant features between the active microbiomes of sites 2 and 3 in August 2022 (OVER-tag – enriched contrast; UNDER-tag – enriched reference).

| Functional category | Enriched features | Direction / enriched site |
|---|---|---|
| Amino acid biosynthesis / tryptophan pathway | Part of a heterotetrameric complex that catalyzes the two-step biosynthesis of anthranilate, an intermediate in the biosynthesis of L-tryptophan | UNDER / Site 2 |
| Cysteine-rich protein/domain annotation | Cysteine-rich domain | UNDER / Site 2 |

Table S22. Summary of the differentially abundant features between the active microbiomes October 2022 / Site1 / Control vs Water (OVER-tag – enriched contrast; UNDER-tag – enriched reference).

| Functional category | Enriched features | Direction / Enriched treatment |
| --- | --- | --- |
| Central carbon metabolism | Phosphoenolpyruvate carboxykinase C-terminal P-loop domain; Glucose Sorbosone dehydrogenase | UNDER/Control |
| Nucleotide / RNA-related processes | Nucleotidyl transferase; DbpA RNA binding domain | UNDER/Control |
| Membrane lipid modification | cyclopropane-fatty-acyl-phospholipid synthase activity; cyclopropane-fatty-acyl-phospholipid synthase | UNDER/Control |
| Glycosyl transfer / carbohydrate-related cell surface processes | Glycosyl transferase | UNDER/Control |
| Amino acid metabolism / biosynthesis | Belongs to the aspartokinase family; amidinotransferase; dimethylargininase activity | UNDER/Control |
| DNA repair / genome maintenance | class I DNA-(apurinic or apyrimidinic site) endonuclease activity | UNDER/Control |
| Thiamine biosynthesis / vitamin metabolism | thiamine-phosphate diphosphorylase activity; Condenses THZ-P and HMP-PP to form thiamine monophosphate | UNDER/Control |
| Sporulation / dormancy | sporulation resulting in formation of a cellular spore | UNDER/Control |

Table S23. Summary of the differentially abundant features between the active microbiomes October 2022 / Site1 / Control vs Nutrients (OVER-tag – enriched contrast; UNDER-tag – enriched reference).

| Functional category | Enriched features | Direction/Enriched treatment |
| --- | --- | --- |
| Cofactor / radical SAM / Fe-S-related functions | SMART Elongator protein 3 MiaB NifB | UNDER/Control |
| DNA repair / genome maintenance | Belongs to the FPG family | UNDER/Control |
| Thiamine biosynthesis / vitamin metabolism | Thiamine-phosphate diphosphorylase activity; Condenses THZ-P and HMP-PP to form thiamine monophosphate | UNDER/Control |
| General isomerase activity | Isomerase | UNDER/Control |
| Fatty acid oxidation / acetyl-CoA metabolism | Catalyzes the synthesis of acetoacetyl coenzyme A from two molecules of acetyl coenzyme A; can also act as a thiolase | UNDER/Control |
| Carbohydrate oxidation / glucose metabolism | Glucose dehydrogenase C-terminus | UNDER/Control |
| Central carbon metabolism / pentose phosphate pathway | Transketolase central region | UNDER/Control |
| Glucuronate metabolism | Glucuronate isomerase; glucuronate isomerase; glucuronate isomerase activity | UNDER/Control |
| Protein dephosphorylation / signaling regulation | Protein phosphatase | UNDER/Control |

Table S24. Summary of the differentially abundant features between the active microbiomes October 2022 / Site1 / Water vs Nutrients (OVER-tag – enriched contrast; UNDER-tag – enriched reference).

| Functional category | Enriched features | Direction / Enriched treatment |
| --- | --- | --- |
| One-carbon / folate metabolism | Methylenetetrahydrofolate reductase | OVER/Nutrients |
| Redox / dehydrogenase activity | dehydrogenase subunit | OVER/Nutrients |
| Carbohydrate metabolism / glycoside hydrolysis | alpha-galactosidase | OVER/Nutrients |
| Two-component regulation / LuxR-family signaling | Two component transcriptional regulator, luxr family | OVER/Nutrients |
| Membrane lipoprotein maturation | Transfers the N-acyl diglyceride group on what will become the N-terminal cysteine of membrane lipoproteins | OVER/Nutrients |

Table S25. Summary of the differentially abundant features between the active microbiomes October 2022 / Site 2 / Control vs Water (OVER-tag – enriched contrast; UNDER-tag – enriched reference).

| Functional category | Enriched features | Direction / Enriched treatment |
| --- | --- | --- |
| Extracellular solute binding / substrate uptake | Bacterial extracellular solute-binding proteins, family 3 | UNDER / Control |
| Peptide catabolism / peptidase activity | peptide catabolic process; peptidase activity, acting on L-amino acid peptides; peptidase M1, membrane alanine aminopeptidase; aminopeptidase N; peptide deformylase activity; Removes the formyl group from the N-terminal Met of newly synthesized proteins | UNDER / Control |
| Phospholipid metabolism / membrane remodeling | Phospholipase D Transphosphatidylase | UNDER / Control |
| DNA competence / DNA uptake | competence protein ComEA helix-hairpin-helix repeat region | UNDER / Control |
| Signal transduction / anti-sigma regulation | Anti-Sigma regulatory factor (Ser Thr protein kinase); Sigma 54 modulation protein / S30EA ribosomal protein; WD domain, G-beta repeat; WD domain, G-beta repeat | UNDER / Control |

| | | |
| --- | --- | --- |
| Cobalamin / corrinoid biosynthesis | Required for both de novo synthesis of the corrin ring for the assimilation of exogenous corrinoids; aerobic cobalamin biosynthetic process; ATP corrinoid adenosyltransferase BtuR CobO CobP | UNDER / Control |
| Cyclic nucleotide metabolism / adenylate-guanylate cyclase | cyclic purine nucleotide metabolic process; Pfam Adenylate and Guanylate cyclase catalytic domain; PFAM Adenylate and Guanylate cyclase catalytic domain | UNDER / Control |
| Photosystem II repair / photosynthetic apparatus maintenance | Plays a role in the repair and/or biogenesis of the calcium-manganese-oxide cluster; photosystem II repair | UNDER / Control |
| Protein secretion / translocation | Twin-arginine translocation TatB system; SecD/SecF GG Motif | UNDER / Control |
| Sulfur carrier / sulfur metabolism | Belongs to the sulfur carrier protein TusA family; sulfur carrier activity | UNDER / Control |
| Dehydratase activity / general enzyme function | dehydratase | UNDER / Control |
| Glutathione biosynthesis / redox protection | Belongs to the prokaryotic GSH synthase family | UNDER / Control |
| Antibiotic resistance / transcriptional regulation | helix_turn_helix multiple antibiotic resistance protein | UNDER / Control |
| Carbohydrate degradation | Alpha amylase, C-terminal all-beta domain | UNDER / Control |
| ATPase activity | Archaeal ATPase | UNDER / Control |
| Electron transport / Fe-S and respiratory chain | Rieske 2Fe-2S domain; cytochrome c biogenesis protein; NADH ubiquinone oxidoreductase 20 kDa subunit | UNDER / Control |
| Methyltransferase activity | methyltransferase | UNDER / Control |
| Thioredoxin / redox-related function | Thioredoxin-like domain | UNDER / Control |
| Unknown / poorly characterised protein | InterPro IPR018971; Protein of unknown function DUF1997; Psort location Cytoplasmic, score 9.26; small subunit | UNDER / Control |
| Cobalamin binding | cobalamin binding | OVER / Water |
| Sec translocation channel | Essential subunit of the Sec protein translocation channel SecYEG | OVER / Water |
| Dehydrogenase / redox metabolism | Dehydrogenases with different specificities, related to short-chain alcohol dehydrogenases | OVER / Water |
| Photosynthetic light-harvesting protein | allophycocyanin alpha subunit | OVER / Water |

Table S26. Summary of the differentially abundant features between the active microbiomes October 2022 / Site 2 / Control vs Nutrients (OVER-tag – enriched contrast; UNDER-tag – enriched reference).

| Functional category | Enriched features | Direction / Enriched treatment |
| --- | --- | --- |
| Glutathione / oxidative stress response | glutathione peroxidase activity; Belongs to the glutathione peroxidase family | UNDER / Control |
| Amino-acyl transfer / transferase activity | transferase activity, transferring amino-acyl groups | OVER / Nutrients |
| RNA helicase / RNA metabolism | Superfamily II RNA helicase | OVER / Nutrients |
| Cobalamin / corrinoid biosynthesis | Cobyrinic acid ac-diamide synthase; Precorrin-6x reductase; precorrin-6A reductase activity; Precorrin-6x reductase CbiJ CobK | OVER / Nutrients |
| Nucleotide metabolism / hydrolase activity | Nudix hydrolase; guanosine pentaphosphate catabolic process; Ppx GppA phosphatase | OVER / Nutrients |
| Heme / chlorophyll / tetrapyrrole biosynthesis | Involved in the heme and chlorophyll biosynthesis; catalyzes aerobic oxidative decarboxylation of coproporphyrinogen-III | OVER / Nutrients |
| Lipid transport / polyketide-related domains | Polyketide cyclase dehydrase and lipid transport | OVER / Nutrients |
| Cellulose / carbohydrate degradation | cellulase activity; Belongs to the glycosyl hydrolase 8 family; Glycosyl hydrolases family 8 | OVER / Nutrients |
| Cell wall / peptidoglycan biosynthesis | UDP-N-acetylmuramoylalanine-D-glutamate ligase activity; Cell wall formation; catalyzes addition of glutamate to UDP-N-acetylmuramoyl-L-alanine | OVER / Nutrients |
| Protein turnover / proteolysis | Presumably involved in the processing and regular turnover of intracellular proteins; ATP-dependent protease La / LON | OVER / Nutrients |
| Sugar metabolism / isomerase activity | mannose-6-phosphate isomerase; Bacterial fructose-1,6-bisphosphatase, glpX-encoded | OVER / Nutrients |
| Nucleotide-binding domains / ATPase-related regulation | Large family of predicted nucleotide-binding domains; Response regulator containing CheY-like receiver, AAA-type ATPase, and DNA-binding domains | OVER / Nutrients |
| Histidine / amino acid biosynthesis | Required for the first step of histidine biosynthesis; histidine biosynthetic process; Amino acid kinase family | OVER / Nutrients |
| Osmoprotection / glycine betaine | Glycine betaine | OVER / Nutrients |

| | | |
|---|---|---|
| Isochorismate / aromatic compound-related metabolism | Isochorismatase family | OVER / Nutrients |
| Lipid A / lipopolysaccharide biosynthesis | Condensation of UDP-2,3-diacylglucosamine and 2,3-diacylglucosamine-1-phosphate to form lipid A disaccharide; lipid-A-disaccharide synthase activity; nucleoside-diphosphate-sugar pyrophosphorylase involved in lipopolysaccharide biosynthesis | OVER / Nutrients |
| Cytochrome / electron transport | Cytochrome C assembly protein; ubiquinone binding; NADH:flavin oxidoreductase / NADH oxidase family | OVER / Nutrients |
| Transcriptional regulation | transcription regulator activity; Sigma-70, region 4; transcription regulator containing HTH domain; Global regulator protein family | OVER / Nutrients |
| RNA methylation / rRNA modification | Specifically methylates cytosine at position 967 of 16S rRNA; RNA methylation | OVER / Nutrients |
| Restriction-modification / DNA-associated defense | type III restriction protein res subunit | OVER / Nutrients |
| Mo-molybdopterin cofactor / sulfur transfer | Mo-molybdopterin cofactor metabolic process; Required for formate dehydrogenase activity; acts as a sulfur carrier protein | OVER / Nutrients |
| Transcription antitermination / rRNA transcription | Involved in transcription antitermination; required for transcription of ribosomal RNA genes | OVER / Nutrients |
| Ion transport / P-type ATPase | ATPase, P-type, K Mg Cd Cu Zn Na Ca Na H-transporter | OVER / Nutrients |
| Heat shock / protein stress response | heat shock protein 70 | OVER / Nutrients |
| Translation regulation | negative regulation of translational initiation | OVER / Nutrients |
| Hydrocarbon / aromatic compound oxidation | Methane/Phenol/Toluene Hydroxylase | OVER / Nutrients |
| Proline biosynthesis / osmotic stress-related metabolism | Catalyzes the reduction of 1-pyrroline-5-carboxylate to L-proline; pyrroline-5-carboxylate reductase activity | OVER / Nutrients |
| Photosynthetic light-harvesting / phycobilisome-related proteins | CpcD/allophycocyanin linker domain; CpcD allophycocyanin linker domain | OVER / Nutrients |
| Sugar nucleotide biosynthesis | glucose-1-phosphate cytidylyltransferase | OVER / Nutrients |
| Sugar transport / major facilitator superfamily | Belongs to the major facilitator superfamily; Sugar transporter family | OVER / Nutrients |
| Cation transport / metal homeostasis | Cation diffusion facilitator family transporter | OVER / Nutrients |
| Structural / extracellular domains | Pkd domain containing protein | OVER / Nutrients |

Table S27. Summary of the differentially abundant features between the active microbiomes October 2022 / Site 2 / Water vs Nutrients.

| Functional category | Original features | Direction/ Enriched treatment |
| --- | --- | --- |
| Dehydrogenase / redox metabolism | Dehydrogenases with different specificities, related to short-chain alcohol dehydrogenases | UNDER / Water |
| Chromatin/SWI-like domain annotation | SWI complex, BAF60b domains | UNDER / Water |
| BolA/IbaG family / stress-related regulation | Belongs to the BolA IbaG family | UNDER / Water |
| Rubrerythrin / oxidative stress protection | Rubrerythrin | UNDER / Water |
| Mobile genetic elements | Transposase domain DUF772 | UNDER / Water |
| Mannose-ethanolamine / phosphotransferase activity | mannose-ethanolamine phosphotransferase activity | OVER / Nutrients |
| Amino-acyl transfer / transferase activity | transferase activity, transferring amino-acyl groups | OVER / Nutrients |
| RNA methylation / methyltransferase activity | SAM-binding methyltransferase / RNA M5U methyltransferase family; Methyltransferase; methyltransferase; RNA methylation; 16S rRNA cytosine methyltransferase | OVER / Nutrients |
| Cobalamin / corrinoid metabolism | cobalamin metabolic process; alpha-ribazole phosphatase activity; Precorrin-6x reductase; precorrin-6A reductase activity; cobyrinic acid amidation; corrinoid adenosylation; aerobic cobalamin biosynthetic process; ATP corrinoid adenosyltransferase BtuR/CobO/CobP; cobalamin biosynthesis protein CbiG | OVER / Nutrients |
| Toxin-antitoxin / mobile elements | Antitoxin component of a toxin-antitoxin module; transposase; Resolvase | OVER / Nutrients |
| Carbohydrate metabolism / glycoside hydrolysis | fructose 2,6-bisphosphate metabolic process; 1,4-alpha-glucan branching enzyme; glycosyl hydrolase family 8; cellulase D family; dTDP-glucose 4,6-dehydratase; alpha amylase C-terminal domain; fructose-1,6-bisphosphatase; glucose-1-phosphate cytidylyltransferase; phosphoglycerate mutase family | OVER / Nutrients |
| Lipid A / LPS / cell envelope biosynthesis | acyl-ACP–UDP-N-acetylglucosamine O-acyltransferase; lipid A biosynthesis; lipopolysaccharide N-acetylmannosaminouronosyltransferase; lipid-A-related functions; penicillin-binding protein 1C; penicillin binding; cell envelope-related transcriptional attenuator; phospholipid glycerol acyltransferase; | OVER / Nutrients |

| | | |
|---|---|---|
| | involved in lipopolysaccharide synthesis | |
| Peptide/protein metabolism and translation rescue | peptide catabolic process; methionyl-tRNA formyltransferase activity; SmpB/tmRNA trans-translation; peptidase M1; peptide chain release factor 1; signal peptide peptidase SppA; leucyl-tRNA synthetase; elongation factor G domain IV; trans-translation-dependent protein tagging | OVER / Nutrients |
| Heme/chlorophyll/tetrapyrrole biosynthesis | heme and chlorophyll biosynthesis / coproporphyrinogen oxidation; coproporphyrinogen oxidase activity | OVER / Nutrients |
| Secretion / pili / membrane protein systems | Flp/Fap pilin component; bacterial type II secretion system protein F domain; bacterial type II secretion system protein F domain | OVER / Nutrients |
| Lipid transport / polyketide-related domains | Polyketide cyclase dehydrase and lipid transport | OVER / Nutrients |
| Respiratory electron transport / redox chain | respiratory electron transport chain; thiosulfate reductase cytochrome B subunit; cytochrome C assembly protein; ubiquinone binding; NADH ubiquinone oxidoreductase 20 kDa subunit; Rieske 2Fe-2S domain; cytochrome b6-f complex component | OVER / Nutrients |
| Isoprenoid biosynthesis | CDP-ME2P to ME-CPP / isoprenoid precursor biosynthesis; 2-C-methyl-D-erythritol 2,4-cyclodiphosphate synthase activity | OVER / Nutrients |
| Exopolysaccharide / glycosyltransferase | Exopolysaccharide biosynthesis polyprenyl glycosylphosphotransferase; glycosyltransferase 26 family; exopolysaccharide biosynthesis polyprenyl glycosylphosphotransferase | OVER / Nutrients |
| Cofactor / nicotinate metabolism | nicotinate phosphoribosyltransferase; beta-nicotinate D-ribonucleotide synthesis; negative regulation of quinolinate biosynthetic process | OVER / Nutrients |
| Nucleotide metabolism / hydrolases | Nudix hydrolase; nucleoside-triphosphate diphosphatase activity; type I phosphodiesterase nucleotide pyrophosphatase; Ppx/GppA phosphatase; guanosine pentaphosphate catabolic process | OVER / Nutrients |
| Response regulation / signal transduction | CheY-like receiver AAA-type ATPase DNA-binding response regulator; response regulator receiver; Response regulator receiver domain; protein kinase; global regulator protein family | OVER / Nutrients |
| Amino acid biosynthesis / nitrogen metabolism | histidine biosynthetic process; amino acid kinase family; homoserine dehydrogenase; glutamate dehydrogenase; glutamate synthase conserved region; anthranilate phosphoribosyltransferase; DAHP synthetase; proline biosynthesis / pyrroline-5-carboxylate reductase; dimethylargininase; amidinotransferase | OVER / Nutrients |
| Osmoprotection / glycine | Glycine betaine; glycine betaine transport | OVER / |

| | | |
|---|---|---|
| betaine | | Nutrients |
| Phosphatase activity / phosphorus-related metabolism | alkaline phosphatase family; alkaline phosphatase activity; Alkaline phosphatase | OVER / Nutrients |
| Mo-molybdopterin / sulfur carrier pathways | Mo-molybdopterin cofactor metabolic process; TusA sulfur carrier protein; sulfur carrier activity; sulfur transfer to molybdenum cofactor for formate dehydrogenase; DNA sulfur modification protein DndD | OVER / Nutrients |
| Photosystem / light-harvesting functions | photosystem II repair; photosystem II core subunit; calcium-manganese-oxide cluster repair/biogenesis; CpcD/allophycocyanin linker domain; cytochrome b6-f complex component | OVER / Nutrients |
| DNA/RNA processing and replication | single-strand binding protein; ATP-dependent DNA helicase; exonuclease involved in RNA processing; DNA replication / RNA primer synthesis | OVER / Nutrients |
| Restriction / defense / pathogenesis annotations | type III restriction protein res subunit; pathogenesis | OVER / Nutrients |
| Transporters | P-type ATPase ion transporter; major facilitator superfamily sugar transporter; ABC-type branched-chain amino acid transport | OVER / Nutrients |
| Heat shock / stress response | heat shock protein 70 | OVER / Nutrients |
| Hydrocarbon/aromatic compound oxidation | Methane/Phenol/Toluene Hydroxylase; MmoB/DmpM family | OVER / Nutrients |
| Unknown / poorly characterised | Pkd domain containing protein; Maf-like protein; DUF4114; hmm pf01385; SPTR All5310 protein; Psort cytoplasmic annotation | OVER / Nutrients |

Table S28. Summary of the differentially abundant features between the active microbiomes October 2022 / Site 3 / Water vs Nutrients (OVER-tag – enriched contrast; UNDER-tag – enriched reference).

| Functional category | Enriched features | Direction / Enriched treatment |
| --- | --- | --- |
| Outer membrane porin / passive diffusion | Forms passive diffusion pores that allow small molecular weight hydrophilic materials across the outer membrane | UNDER / Water |
| Histidine biosynthesis / amino acid metabolism | Required for the first step of histidine biosynthesis. May allow the feedback regulation of ATP phosphoribosyltransferase activity by histidine | OVER / Nutrients |
| Histidine biosynthesis / amino acid metabolism | histidine biosynthetic process | OVER / Nutrients |

Table S29. Summary of the differentially abundant features between the active microbiomes March 2023 / Site 1 / Control vs Water (OVER-tag – enriched contrast; UNDER-tag – enriched reference).

| Functional category | Enriched features | Direction / Enriched treatment |
| --- | --- | --- |
| Trehalose / carbohydrate storage and utilization | Trehalose synthase; Trehalose utilisation | UNDER / Control |
| Glycoside hydrolysis / carbohydrate degradation | Alpha-1,2-mannosidase; Glycosyl hydrolase family 92; Glycosyl hydrolase family 1; Glycosyl hydrolase family 76; Glycosyl hydrolase family 3 C-terminal domain; Glycosyl hydrolase 57 family; Converts Man-Glc to mannose-1-phosphate and glucose | UNDER / Control |
| Cell shape / cell wall-associated processes | Cell shape determining protein MreB/Mrl family; cell shape determining protein MreB/Mrl family; NLP/P60 protein; pfam nlp p60 | UNDER / Control |
| Carbon metabolism / central metabolic pathways | Xylose isomerase-like TIM barrel; malate synthase activity; glycolate utilization / malate synthase; glycerone kinase activity; dihydroxyacetone kinase; glucose-6-phosphate dehydrogenase subunit; phosphoglycerate mutase activity; D-galactarate dehydratase / Altronate; Altronate dehydratase | UNDER / Control |

| | | |
|---|---|---|
| Carbon concentration / inorganic carbon metabolism | reversible hydration of carbon dioxide; carbonate dehydratase activity | UNDER / Control |
| Methyltransferase / one-carbon-related functions | SAM-dependent methyltransferase activity; S-adenosyl methyltransferase; protein-glutamate methylesterase activity; methenyltetrahydrofolate cyclohydrolase activity; methylenetetrahydrofolate oxidation / 10-formyltetrahydrofolate production | UNDER / Control |
| Riboflavin / vitamin-related metabolism | Converts 2,5-diamino-6-ribosylamino-pyrimidinone phosphate into riboflavin-pathway intermediate; 5-amino-6-phosphoribosylamino uracil reductase activity | UNDER / Control |
| Sulfur / sulfate metabolism | Serine acetyltransferase; Arylsulfatase; Arylsulfatase A; COG3119 Arylsulfatase A and related enzymes; sulfate adenylyltransferase family | UNDER / Control |
| Transport systems | cobalamin transport; ABC-type Fe3+-hydroxamate transport system, periplasmic component; anion transmembrane transporter activity; sodium solute symporter family | UNDER / Control |
| Aromatic compound / organic acid metabolism | Xanthine dehydrogenase; homogentisate 1,2-dioxygenase; phenylacetate-CoA oxygenase; aerobic carbon monoxide dehydrogenase large subunit | UNDER / Control |
| Amino acid metabolism | ammonia-lyase activity; histidine ammonia-lyase; arginine; arginine deiminase activity; glutamate catabolic process to 2-oxoglutarate; phosphoribosylamine-glycine ligase activity; N-acyl-D-aspartate D-glutamate deacylase | UNDER / Control |
| DNA replication / repair / genetic regulation | DNA helicase; integration host factor; DNA polymerase III alpha subunit; PucR C-terminal helix-turn-helix domain | UNDER / Control |
| Protein turnover / proteasome / peptidase functions | Proteasomal ATPase OB/ID domain; Zn peptidase; Hydrolase | UNDER / Control |
| Redox / thioredoxin / Fe-S functions | Thioredoxin-domain protein; Iron-sulfur binding protein C-terminal; dehydrogenase subunit; glyoxalase-like domain | UNDER / Control |
| Membrane insertion / membrane protein biogenesis | Membrane protein insertase YidC/Oxa1 family; 60 kDa inner membrane insertion protein | UNDER / Control |
| LPS / outer membrane-related processes | lipopolysaccharide transport; involved in LPS assembly at the outer membrane | UNDER / Control |
| Photosynthesis / light-harvesting-related functions | Phycobilisome protein | UNDER / Control |
| Mobile genetic elements | Transposase, Mutator family | UNDER / Control |

| | | |
|---|---|---|
| Ribosomal / translation-related function | Ribosomal protein S8 | OVER / Water |
| Electron transfer / redox metabolism | Electron transfer flavoprotein-ubiquinone oxidoreductase | OVER / Water |
| Lipid / acyltransferase metabolism | Phosphate acyltransferases | OVER / Water |
| Methyl cycle / SAH metabolism | S-adenosyl-L-homocysteine hydrolase, NAD-binding domain | OVER / Water |

Table S30. Summary of the differentially abundant features between the active microbiomes March 2023 / Site 1 / Control vs Nutrients (OVER-tag – enriched contrast; UNDER-tag – enriched reference).

| **Functional category** | **Enriched features** | **Direction / Enriched treatment** |
|---|---|---|
| Membrane microdomain / SPFH-Band 7 family | SPFH domain Band 7 family | UNDER / Control |
| Surface/extracellular protein domains | Bacterial Ig-like domain group 2 | UNDER / Control |
| Sigma-54 modulation / ribosomal-associated regulation | Sigma 54 modulation/S30EA ribosomal protein C terminus | UNDER / Control |
| Nitrogen ($NH3$) assimilation / glutamine metabolism | Glutamine synthetase, catalytic | UNDER / Control |
| Purine / histidine-related biosynthesis | 1-(5-phosphoribosyl)-5-[(5-phosphoribosylamino)methylideneamino]imidazole-4-carboxamide isomerase activity; 1-(5-phosphoribosyl)-5-phosphoribosylamino methylideneamino imidazole-4-carboxamide isomerase | UNDER / Control |
| RNA processing / ribonuclease activity | dsRNA digestion and rRNA/mRNA/tRNA/CRISPR RNA processing; ribonuclease III activity | UNDER / Control |
| ATPase activity | COG0433 Predicted ATPase | UNDER / Control |
| Proteolysis | Peptidase S53 | UNDER / Control |
| Cupin domain / enzymatic stress-related domain | Cupin domain | OVER / Nutrients |
| Sigma-54 transcriptional regulation | RNA polymerase sigma-54 factor | OVER / Nutrients |
| ATP-dependent helicase / RNA- | ATP-dependent helicase HrpA | OVER / Nutrients |

| | | |
| --- | --- | --- |
| DNA metabolism | | |
| Cell wall / polysaccharide precursor metabolism | UDP-glucose/GDP-mannose dehydrogenase family, central domain | OVER / Nutrients |
| Methyl cycle / SAH metabolism | S-adenosyl-L-homocysteine hydrolase, NAD binding domain | OVER / Nutrients |
| RNA turnover / RNA-binding proteins | Polyribonucleotide nucleotidyltransferase, RNA binding domain | OVER / Nutrients |
| Isochorismate-related metabolism | Isochorismatase family | OVER / Nutrients |
| Fatty acid biosynthesis | 3-Oxoacyl-[acyl-carrier-protein] synthase III C terminal | OVER / Nutrients |

Table S31. Summary of the differentially abundant features between the active microbiomes March 2023 / Site 1 / Water vs Nutrients (OVER-tag – enriched contrast; UNDER-tag – enriched reference).

| Functional category | Enriched features | Direction / Enriched treatment |
| --- | --- | --- |
| Protein unfolding / chaperone-protease system | HslU chaperone activity; ATP hydrolysis required for unfolding protein substrates before HslV hydrolysis | UNDER / Water |
| Catalase / oxidative stress protection | Catalase domain protein | UNDER / Water |
| Nitrogen assimilation | Glutamine synthetase, catalytic | UNDER / Water |
| Methyltransferase activity | Methyltransferase type 11 | UNDER / Water |
| Signal peptide / lipoprotein processing | Removal of signal peptides from prolipoproteins | UNDER / Water |
| Xanthine / aldehyde oxidation | Aldehyde oxidase and xanthine dehydrogenase domain | UNDER / Water |
| Cytochrome assembly / heme export | cytochrome complex assembly; heme export to periplasm for c-type cytochrome biogenesis | UNDER / Water |
| NADH dehydrogenase / respiratory metabolism | NADH dehydrogenase, FAD-containing subunit | UNDER / Water |
| Thioesterase / thiolester metabolism | thiolester hydrolase activity; Thioesterase superfamily protein | OVER / Nutrients |
| Pilus assembly / surface structures | Pilus assembly protein PilP; pilus assembly protein pilP | OVER / Nutrients |
| Sulfur / thiosulfate metabolism | Thiosulfate reductase cytochrome B subunit; TIGRFAM sulfate adenylyltransferase small subunit | OVER / Nutrients |

| | | |
|---|---|---|
| Protein kinase / phosphorylation regulation | Serine Protein Kinase; COG0515 Serine/threonine protein | OVER / Nutrients |
| Phosphatase / nucleotide-related metabolism | phosphatase activity; HAD-like hydrolase superfamily; UMP catabolic process | OVER / Nutrients |
| Arginine / amino acid metabolism | arginine decarboxylase activity; arginine; arginine deiminase activity; amidinotransferase; N-acyl-D-aspartate D-glutamate deacylase | OVER / Nutrients |
| Fatty acid / lipid metabolism | 3-hydroxyacyl-CoA dehydrogenase; phosphatidylserine decarboxylase activity; phosphatidylethanolamine metabolic process; phosphatidylethanolamine formation from phosphatidylserine | OVER / Nutrients |
| Carbohydrate degradation / binding | glycosyl hydrolase 12 / cellulase H family; cellulose binding; xylose isomerase-like TIM barrel; PFAM Glucose Sorbosone dehydrogenase; pectate lyase superfamily protein | OVER / Nutrients |
| ATP-dependent helicases / DNA-RNA metabolism | TIGRFAM ATP-dependent helicase HrpA; ATP-dependent helicase; DNA topological change; Atp-dependent helicase | OVER / Nutrients |
| Transport systems | ABC transporter ATP-binding protein; amino acid-transporting ATPase activity; bacterial solute-binding protein family 3; P-type ATPase; magnesium influx protein; TonB-dependent receptor; ABC-type Fe3 transport system periplasmic component; CydDC cysteine exporter family; general transport system periplasmic component | OVER / Nutrients |
| UDP-glucose / cell wall-polysaccharide precursor metabolism | UDP-glucose/GDP-mannose dehydrogenase family; UDP-glucose 6-dehydrogenase activity | OVER / Nutrients |
| Aromatic compound metabolism | Phenylacetate-CoA oxygenase reductase PaaK subunit; protein possibly involved in aromatic compound catabolism; indolepyruvate ferredoxin oxidoreductase | OVER / Nutrients |
| Translation / ribosomal function | Ribosomal protein L33; translational accuracy with S4 and S5; tRNA threonylcarbamoyladenosine modification; tyrosine-tRNA ligase activity; tyrosine attachment to tRNA; AAA domain | OVER / Nutrients |
| Redox / disulfide / Fe-S / iron metabolism | Protein-disulfide isomerase; ferredoxin-like domain; iron-storage protein; thioredoxin-domain protein; FeS assembly protein; Rieske 2Fe-2S iron-sulphur domain | OVER / Nutrients |
| Membrane proteins / membrane insertion / resistance | TerC membrane protein, possibly tellurium resistance; HlyD membrane-fusion protein of T1SS; membrane protein insertion/folding; metalloendopeptidase-related membrane proteins; membrane protease subunit stomatin/prohibitin | OVER / Nutrients |
| Circadian / cyanobacterial regulatory proteins | KaiC; circadian clock protein KaiC | OVER / Nutrients |

| | | |
| --- | --- | --- |
| Histidine kinase / regulatory domains | HWE histidine kinase; Crp-like helix-turn-helix domain; UTRA; cold-shock DNA-binding domain | OVER / Nutrients |
| Central carbon / dehydrogenase metabolism | carbon dioxide binding; zinc-containing alcohol dehydrogenase; aldehyde dehydrogenase; ketone body catabolic process; CoA transferase; ILVD/EDD family; threonine dehydratase; L-threonine ammonia-lyase activity | OVER / Nutrients |
| Respiratory electron transport | respiratory electron transport chain; NADH ubiquinone oxidoreductase 20 kDa subunit; protoheme IX farnesyltransferase activity; heme O formation from heme B | OVER / Nutrients |
| Motility / secretion / extracellular structures | Flagellar biosynthesis protein FliO; pilus assembly protein PilP; HlyD membrane-fusion protein of type I secretion system | OVER / Nutrients |
| Mobile genetic elements / secondary metabolism | Transposase, IS4-like; non-ribosomal peptide synthetase | OVER / Nutrients |
| Unknown / broad protein domains | Pkd domain containing protein; DUF4118; CarD-like annotation; HupF/HypC family | OVER / Nutrients |
